# A horizontally acquired D-lactate dehydrogenase influences metabolism and host-associated phenotypes in *Cryptococcus neoformans*

**DOI:** 10.64898/2026.12.04.770833

**Authors:** Márcia David-Palma, J. Alberto Patiño-Medina, Tzu-Hsuan Yang, Po-Hsun Wang, Andrey M. Yurkov, Marco A. Coelho, Chiung-Wen Mary Chang, Arturo Casadevall, Joseph Heitman

**Affiliations:** Department of Molecular Genetics and Microbiology, Duke University Medical Center, Durham, NC 27710; Department of Molecular Microbiology and Immunology, Johns Hopkins Bloomberg School of Public Health, Johns Hopkins University, Baltimore, MD21205; Graduate Institute of Biochemistry and Molecular Biology, College of Medicine, China Medical University, Taichung, Taiwan; Institute of Biological Chemistry, Academia Sinica, Taipei, Taiwan; Leibniz Institute DSMZ-German Collection of Microorganisms and Cell Cultures, Braunschweig, Germany; Division of Infectious Diseases, Johns Hopkins School of Medicine, Baltimore, MD, 21205

**Keywords:** *Cryptococcus*, D-lactate dehydrogenate, Horizontal gene transfer

## Abstract

Horizontal gene transfer (HGT) can expand fungal metabolic capabilities, yet the physiological consequences of acquired genes often remain unclear. Comparative genomics previously identified a horizontally acquired gene (*DLD1*, CNAG_00832) restricted to the pathogenic *Cryptococcus* clade and predicted to encode a D-lactate dehydrogenase. Here, we define the structure and biochemical function of Dld1 and investigate its contribution to *Cryptococcus neoformans* physiology and pathogenesis. Expanded genome sampling confirmed syntenic *DLD1* conservation in all pathogenic species examined and its absence from nonpathogenic relatives. Crystal structures of Dld1 bound to NADH, alone or with oxamate, revealed a conserved catalytic architecture and a previously uncharacterized loop required for activity. Purified Dld1 catalyzed NAD(H)-dependent interconversion of pyruvate and D-lactate *in vitro*, favoring pyruvate reduction over D-lactate oxidation by nearly two orders of magnitude in catalytic efficiency. Deletion of *DLD1* in *C. neoformans* caused no broad defects in stress tolerance, melanization, or mating and no detectable competitive disadvantage, but delayed growth on D-lactate and reduced final yield on pyruvate. On glucose, mutants produced smaller capsules, contained more chitosan, and showed modestly reduced biofilm formation. After pre-growth on glucose, D-lactate, or pyruvate, mutants showed higher mean engulfment by macrophages yet survived macrophage challenge less well only after pre-growth on D-lactate or pyruvate. In *Galleria mellonella*, mutants were attenuated under all pre-growth conditions, whereas no virulence defect was detected in a murine inhalation model. Thus, this pathogen-restricted, horizontally acquired enzyme contributes to carbon source-dependent physiology, cell surface properties, and host interactions without being universally required for virulence.

**Significance Statement:** Pathogenic fungi can acquire new genes through horizontal transfer, potentially expanding their metabolic capabilities, yet the consequences for fungal physiology and pathogenesis remain poorly understood. We show that *DLD1*, a horizontally acquired gene restricted to pathogenic *Cryptococcus* species, encodes an NAD-dependent enzyme that *in vitro* preferentially converts pyruvate to D-lactate. Deletion of *DLD1* alters growth on specific carbon sources and cell surface properties, reduces survival following macrophage challenge after pre-growth on D-lactate or pyruvate, and attenuates virulence in an insect model, while causing no detectable virulence defect in mice. These findings show that an acquired metabolic enzyme can affect fungal physiology and host interactions in a context-dependent manner.

## Introduction

The ability of environmental fungi to cause disease depends on traits that enable survival across diverse environmental and host-associated conditions. *Cryptococcus neoformans* is an environmental basidiomycete yeast classified by the World Health Organization as a critical priority fungal pathogen that can cause life-threatening infections, particularly in individuals with impaired immune function (1–3). Many of the traits that enable *C. neoformans* to cause disease in mammals likely evolved in response to environmental pressures, potentially with some influence from host-associated selection (1, 4). Key virulence traits include production of a polysaccharide capsule, various enzymes such as urease and phospholipase, melanization, and the ability to grow at mammalian body temperature (5–9). Beyond these well-established traits, metabolic adaptation is increasingly recognized as an important component of fungal survival in the host (10, 11). For example, recent work demonstrated that *C. neoformans* adaptation to elevated host CO_2_ concentrations involves coordinated remodeling of central carbon metabolism, oxidative stress buffering, and membrane homeostasis (12).

Lactate and pyruvate metabolism are closely interconnected and play important roles in central carbon metabolism and cellular redox balance (13). At physiological pH, lactic acid exists predominantly as lactate, a three-carbon metabolite with two enantiomeric forms, L-lactate and D-lactate, that have distinct biological sources and metabolic roles (14). In humans and other vertebrates, L-lactate is the predominant enantiomer and is produced mainly through cellular metabolism, particularly when glycolytic activity increases or mitochondrial oxidation is limited (14). For example, a potential Warburg-like metabolic shift associated with increased glycolysis and L-lactate accumulation has been reported in the lungs of rats infected with *C. gattii* (15), while elevated cerebrospinal fluid L-lactate levels have been documented in patients with cryptococcal meningitis (16). In contrast, D-lactate is normally present at comparatively low levels in the human body and can arise either through methylglyoxal metabolism or microbial production, including by lactic acid bacteria in the gut (17). D-lactate dehydrogenases comprise distinct enzyme classes that catalyze reactions involving D-lactate and pyruvate, using different cofactors or electron acceptors, including nicotinamide adenine dinucleotide (NAD), flavin adenine dinucleotide (FAD), or cytochrome c (14). FAD-dependent D-lactate dehydrogenases occur in bacteria, archaea, yeasts, plants, and mammals (18, 19), whereas NAD-dependent D-lactate dehydrogenases have been identified mostly in bacteria and only rarely in fungus-like Oomycetes (14, 20, 20, 21). These NAD-dependent enzymes belong to the D-isomer-specific 2-hydroxyacid dehydrogenase superfamily and are evolutionarily unrelated to FAD-dependent D-lactate dehydrogenases, and to date, their biological functions remain poorly defined (18, 19, 22–24). In fungi, NAD-independent D-lactate dehydrogenases generally localize to mitochondria (25–27). In contrast, NAD-dependent D-lactate dehydrogenases have rarely been reported in fungi, and their subcellular localization and biological roles remain poorly understood (20).

Horizontal gene transfer (HGT) can introduce new metabolic functions into fungal genomes and has been linked to niche adaptation, shifts in nutritional mode, and virulence-associated traits (28). Examples include the acquisition of fructose transporters (29, 30), extensive HGT-mediated remodeling of carbon and vitamin metabolism in yeasts of the *Wickerhamiella/Starmerella* clade (31–33), and the acquisition of bacterial flavohemoglobins that confer nitric oxide resistance in *Malassezia* (34). Our previous comparative genomic analysis of complete genomes from *Cryptococcus* and its sister genus *Kwoniella* identified 57 genes restricted to the pathogenic *Cryptococcus* clade (35). Among these, CNAG_00832 was particularly notable because its closest homologs outside *Cryptococcus* were *Aspergillus* proteins sharing approximately 87% amino acid identity, suggesting horizontal acquisition from an ascomycete lineage. Further phylogenetic analysis placed the *Cryptococcus* homologs within an *Aspergillus* clade, while also suggesting a more ancient bacterial origin for this putative D-lactate dehydrogenase (35). Although CNAG_00832 expression has been documented under various conditions (36–38), the biochemical identity and biological contribution of the encoded protein remained unresolved.

Here, we re-examined the presence and conservation of this gene across an expanded set of *Cryptococcus* and *Kwoniella* species and investigated the structure, catalytic properties, and biological function of its encoded protein. We designate the gene D-lactate dehydrogenase 1 (*DLD1*) and establish through structural and biochemical characterization that Dld1 is a *bona fide* NAD-dependent D-lactate dehydrogenase with a stronger *in vitro* kinetic preference for pyruvate reduction. Using independent *dld1*Δ mutants, we further investigate its contribution to growth, cell surface properties, macrophage interactions, and virulence in two infection models. Our findings reveal selective, context-dependent contributions of this lineage-restricted metabolic enzyme to *C. neoformans* physiology and host interactions.

## Results

### *DLD1* is restricted to the pathogenic *Cryptococcus* clade and encodes a predicted cytosolic D-lactate dehydrogenase

Our previous comparative genomic analysis identified *DLD1* (CNAG_00832) in *C. neoformans* H99 as a gene encoding a putative D-lactate dehydrogenase present in all eight pathogenic *Cryptococcus* species analyzed, but absent from the six nonpathogenic *Cryptococcus* and 15 *Kwoniella* species included in that study (35). Subsequent environmental sampling and genome sequencing added three saprobic species to each genus, expanding the dataset to nine nonpathogenic *Cryptococcus* and 18 *Kwoniella* species (9, 39). We re-examined this broader dataset, including additional genomes from pathogenic species, and confirmed the presence of *DLD1* in all sampled members of the pathogenic *Cryptococcus* clade and its absence from all nonpathogenic *Cryptococcus* and *Kwoniella* species (**Fig. 1A**), supporting its acquisition by the common ancestor of the pathogenic clade. Examination of the genomic region surrounding *DLD1* (located on chromosome 1, approximately 82 kb from the right telomere in *C. neoformans* H99) revealed that the gene occupies a conserved syntenic position across the pathogenic *Cryptococcus* species, with only minor differences in neighboring gene organization (**Fig. 1B**), consistent with stable retention of the locus following its horizontal acquisition.

**Figure 1.**
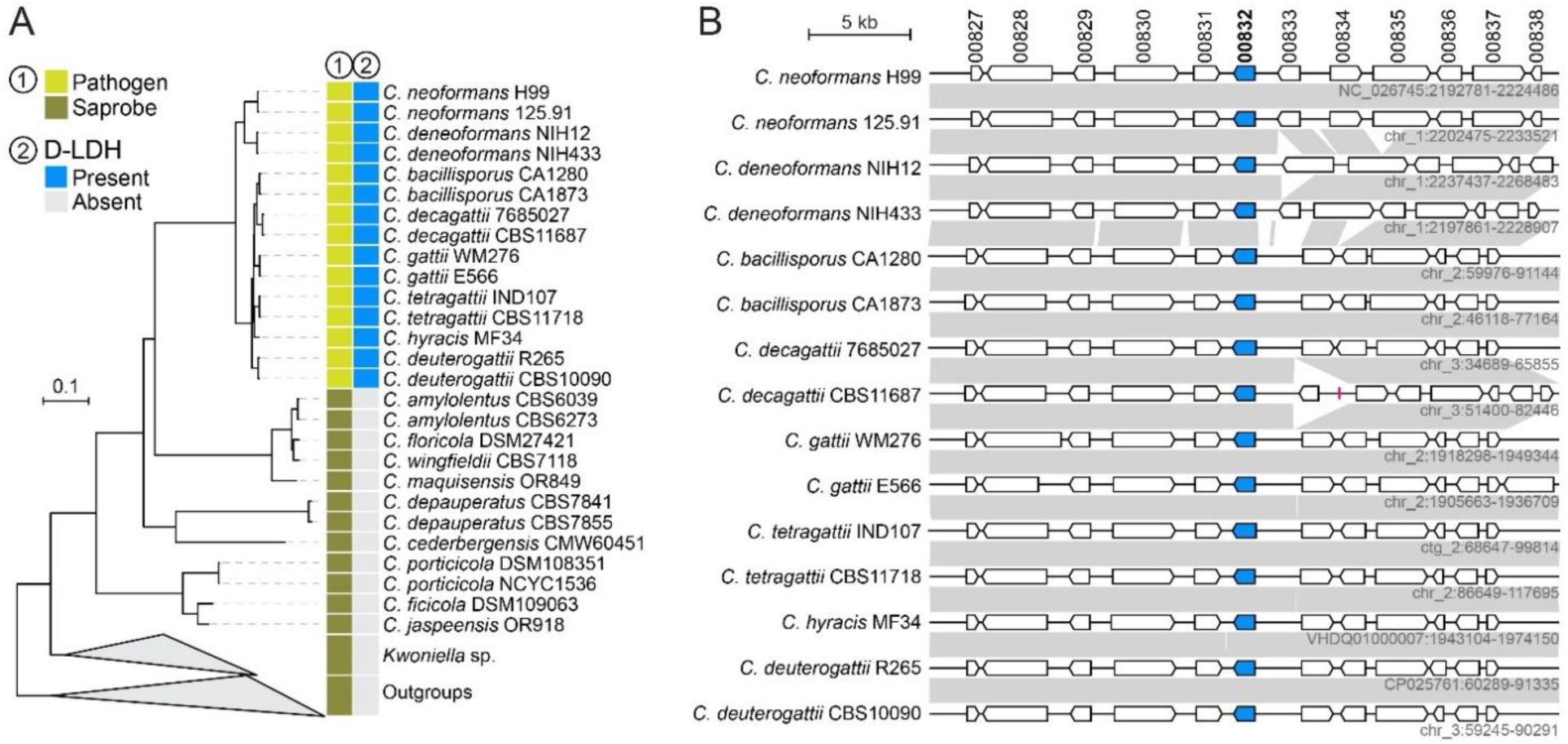
*DLD1* is conserved in pathogenic *Cryptococcus* species and occurs in a conserved genomic context. **(A)** Phylogenetic distribution of the putative D-lactate dehydrogenase gene (*DLD1*; CNAG_00832 in *C. neoformans* H99) across *Cryptococcus* and *Kwoniella*. The maximum-likelihood species phylogeny was adapted from a previous analysis of 3,086 single-copy orthologs (39), with *Kwoniella* and outgroups collapsed. Species names follow updated taxonomy (9). Pathogenic and saprobic species are indicated in yellow-green and olive, respectively, and *DLD1* presence and absence in blue and gray, respectively. Scale bar, substitutions per site. **(B)** Synteny of the *DLD1* locus across the pathogenic *Cryptococcus* strains shown in the phylogeny. Arrows indicate gene orientation, with *DLD1* highlighted in blue and gene identifiers shown for the H99 reference. Gray shading indicates regions of nucleotide sequence similarity identified by BLASTN. Genomic coordinates are shown at right. Scale bar, 5 kb.

To investigate the metabolic context of *DLD1*, we examined the *C. neoformans* H99 pyruvate metabolism pathway using the Kyoto Encyclopedia of Genes and Genomes (KEGG) Pathway and Enzyme databases (40). Dld1 (EC 1.1.1.28) is annotated as an NAD-dependent D-lactate dehydrogenase that catalyzes the reversible conversion of D-lactate and pyruvate. The pathway also includes two additional enzymatic activities associated with D-lactate/pyruvate metabolism: EC 1.1.2.4 (CNAG_01485) and EC 1.1.99.40 (CNAG_02664 and CNAG_03676). These annotated activities differ from that of Dld1: EC 1.1.2.4 catalyzes D-lactate oxidation using cytochrome c as an electron acceptor, whereas EC 1.1.99.40 couples the oxidation of (R)-2-hydroxyglutarate to the reduction of pyruvate, generating D-lactate and 2-oxoglutarate. To further distinguish these enzymes, we predicted their subcellular localization with WoLF PSORT and DeepLoc 2.1 (41, 42). Both tools predicted a cytoplasmatic location for Dld1, whereas the proteins encoded by CNAG_01485, CNAG_02664, and CNAG_03676 were predicted to be mitochondrial (**Dataset S1**), with DeepLoc 2.1 further identifying mitochondrial transit peptides (mTPs) for these three, but not for Dld1. Thus, among the *C. neoformans* enzymes annotated as being associated with D-lactate/pyruvate metabolism, Dld1 is distinguished by its NAD^+^/NADH cofactor and predicted cytosolic localization.

To explore potential functional associations, we next examined genes co-expressed with *DLD1* in the CryptoCEN dataset (43). Gene Ontology (GO) enrichment analysis of the annotated partners with strong co-expression scores (> 0.8), identified six significantly enriched terms after Benjamini–Hochberg correction, predominantly associated with lipid and sphingolipid processes, including sphingolipid and membrane lipid catabolism (**Dataset S1**). These findings suggest that *DLD1* expression is associated with transcriptional programs involving membrane lipid turnover.

### *DLD1* encodes an NAD(H)-dependent D-lactate dehydrogenase

To determine whether *DLD1* encodes an active D-lactate dehydrogenase, the *C. neoformans* protein was expressed in *E. coli* (**Dataset S2**) and purified for structural and enzymatic characterization. Recombinant Dld1 was obtained as a soluble protein with a N-terminal His_6_ tag, migrated at the expected molecular mass of approximately 39 kDa on SDS-PAGE, and its identity was confirmed by mass spectrometry (**Dataset S3**). Dld1 shares approximately 40% sequence identity with bacterial D-lactate dehydrogenases (DLDHs) and, in a structure-based alignment, shows conservation of the coenzyme-binding motif, catalytic residues, and secondary structural elements characteristic of its bacterial NAD-dependent counterparts, supporting its assignment to this enzyme family (*SI Appendix*, **Fig. S1**) (35, 44, 45).

Next, we determined the crystal structure of Dld1 bound to NADH (**Fig. 2A, B** and *SI Appendix*, **Table S1**). The dimeric NADH-bound structure (Dld1:NADH) was determined at 2.1 Å resolution (**Fig. 2A**) and revealed the expected two-domain architecture of an NAD-dependent DLDH, with a catalytic domain (residues 1–102 and 301–331) and an NAD-binding domain (residues 103–300) connected by hinge regions (**Fig. 2B**). The whole NADH molecule occupies a surface cleft between α-helices 4 and 6 and the central parallel β-sheet of the NAD-binding domain (*SI Appendix*, **Fig. S2A**). The major dimeric interface is formed by the Gly266–Asp280 loop of each subunit, with a minor dimeric interface between the two α5 helices, mediated by Glu132 and Asn134 (*SI Appendix*, **Fig. S2B, C**).

**Figure 2.**
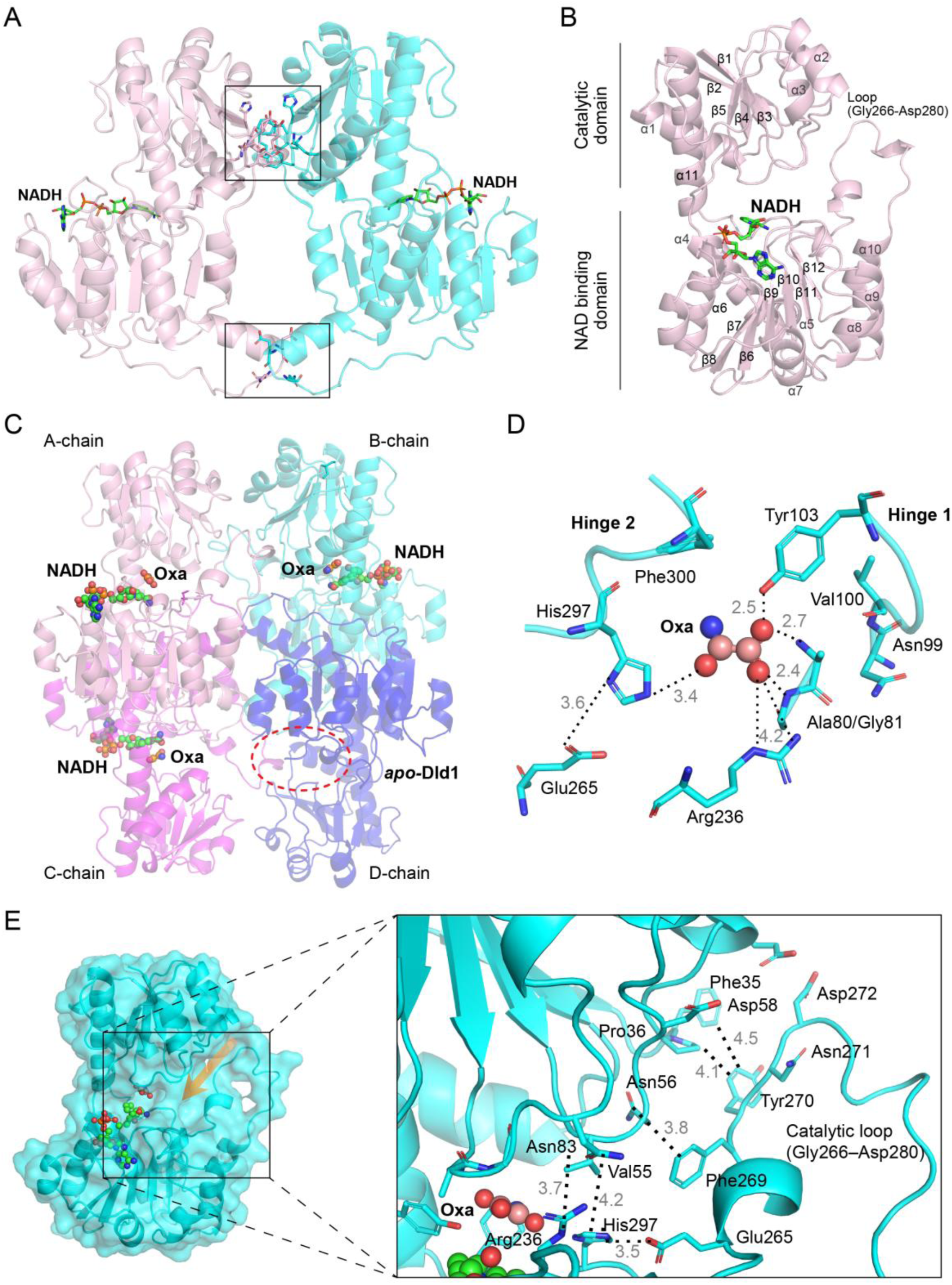
Crystal structures of Dld1 bound to NADH alone or to NADH and oxamate. **(A)** Cartoon representation of two subunits (pink and cyan) of the Dld1–NADH complex, with NADH molecules represented as sticks. Boxes highlight regions of intersubunit contact. **(B)** Catalytic and NAD-binding domains, with labeled secondary-structure elements. **(C)** Cartoon representation of the tetrameric Dld1– NADH–oxamate (Oxa) complex. The four subunits (chains A–D) are shown in different colors, with NADH and oxamate molecules represented as spheres. The red dashed circle highlights the catalytic-loop region (residues 266–280) of the ligand-free subunit (chain D, apo-Dld1). **(D)** Close-up view of oxamate bound to the substrate-binding site, showing surrounding residues and selected interatomic distances (Å). **(E)** Surface representation of Dld1 highlighting the putative substrate-entry channel (boxed region). The orange arrow indicates the proposed pathway of substrate entry toward the active site. The enlarged view shows residues lining the channel, including those in the catalytic loop (Gly266–Asp280), with selected interatomic distances (Å) indicated by dashed lines.

To define the substrate-binding site, we also solved a Dld1 structure in complex with NADH and oxamate (Oxa) at 2.0 Å resolution (**Fig. 2C** and *SI Appendix*, **Table S1**). Oxa is a structural analog of pyruvate and a competitive DLDH inhibitor that has been used to determine the structures of bacterial DLDH ternary complexes (45, 46). The positions of Oxa and NADH were similar to those reported in bacterial DLDH ternary complexes, consistent with a catalytically competent active-site arrangement (**Fig. 2C**). The quaternary structure of Dld1 comprises two dimeric assemblies, each resembling the NADH-bound Dld1 dimer with adjacent catalytic domains (**Fig. 2C**). The two dimers associate in an inverted orientation through interdimeric interfaces formed predominantly by the α4 and α5 helices and the β12 strand of the interacting NAD-binding domains, between subunits A and C and between subunits B and D (**Fig. 2C**). Unexpectedly, no NADH or Oxa was observed in subunit D, which we therefore refer to as *apo*-Dld1 (**Fig. 2C**); its interface with the C subunit differs from the A–B interface because the Gly266–Asp280 loop is disordered and unmodeled in subunit D (*SI Appendix*, **Fig. S3A, B**). The substrate-binding site of Dld1 is located in the catalytic cleft between the catalytic and NAD-binding domains (**Fig. 2D**). The Oxa molecule forms interactions with Ala80 and Gly81, with Tyr103 and His297 contributed by the two hinge regions, and with Arg236 (**Fig. 2D**), as previously reported for bacterial DLDHs (46–50). Glu265 orients the imidazole ring of His297 to position Oxa (**Fig. 2D**).

Substrate molecules (or analogs) have been reported to play a key role in the domain closure motion of bacterial DLDHs, where NADH binding alone does not drive closure (44, 45). In Dld1, however, domain closure is mostly observed upon NADH binding rather than substrate binding (*SI Appendix*, **Fig. S4**). NADH binding also relocated the Gly266-Asp280 loop. This loop region mediates Dld1 dimerization (*SI Appendix*, **Fig. S2B**) and forms close contacts with Phe35, Pro36, Val55, Asn56, and Asn83 of the catalytic domain (**Fig. 2E**), producing a path connecting the substrate binding site to the exterior solvent that likely facilitates substrate entry to the catalytic site. Therefore, we propose this specific loop region (Gly266–Asp280) as a catalytic loop required for full Dld1 activity.

### Catalytic properties of Dld1

Next, to characterize the enzymatic properties of Dld1, we measured its catalytic efficiency in both the reduction of pyruvate and the oxidation of D-lactate, varying one substrate while holding NADH or NAD^+^ constant. In both directions, the velocity-versus-substrate plots followed a typical Michaelis−Menten profile (*SI Appendix*, **Fig. S5A, B**). The *K*_m_ and *V*_max_ values for pyruvate were 1.34 ± 0.25 mM and 376 ± 26 μmol·min^−1^·mg^−1^, giving a turnover number (*k*_cat_) of 242.3 ± 16.9 s^−1^ and a catalytic efficiency (*k*_cat_/*K*_m_) of 180.8 ± 21.8 mM^−1^·s^−1^. In the oxidative direction, Dld1 converted D-lactate to pyruvate with a *K*_m_ of 22.17 ± 1.81 mM, a *V*_max_ of 77.5 ± 1.4 μmol·min^−1^·mg^−1^, a *k*_cat_ of 50.0 ± 0.9 s^−1^ and a catalytic efficiency of 2.26 ± 0.15 mM^−1^·s^−1^ (*SI Appendix*, **Fig. S5B** and **Table S2**). The *K*_m_ value for D-lactate was therefore approximately 17-fold higher than that for pyruvate, and the catalytic efficiency of pyruvate reduction exceeded that of D-lactate oxidation by approximately 80-fold (comparisons with bacterial DLDHs are summarized in **Table S2**). Activity was also strongly pH dependent, and differently so in the two directions: pyruvate reduction was near-maximal between pH 6 and 10, whereas D-lactate oxidation was confined to pH 8–9, peaking at pH 9 and falling below 10% of maximum at all other pH values tested (*SI Appendix*, **Fig. S6D, E** and **Dataset S3**). These results indicate that the enzyme favors pyruvate as a substrate and, near neutrality, operates almost exclusively toward D-lactate and NAD^+^ production.

We next examined the inhibitory effect of oxamate on pyruvate reduction by measuring the inhibitory constant *K*_i_ (5.54 ± 1.46 mM) and IC_50_ (33.44 ± 2.06 mM), which placed Dld1 intermediate among the bacterial DLDHs in oxamate sensitivity (*SI Appendix*, **Fig. S5C, D** and **Table S3**). Lastly, deletion of the Gly266–Asp280 loop proposed from our structural analyses (**Fig. 2E**) abolished Dld1 activity in both pyruvate reduction and D-lactate oxidation (*SI Appendix*, **Fig. S5E, F** and **Dataset S3**). Together with the predicted cytosolic localization, these kinetic, pH and inhibition properties indicate that Dld1 is positioned to generate D-lactate from pyruvate in the *C. neoformans* cytosol.

### *DLD1* is dispensable for broad stress tolerance, melanization, and sexual reproduction

*DLD1* is restricted to the pathogenic *Cryptococcus* clade, so we asked whether its loss affects phenotypes relevant to growth, stress adaptation, or virulence in a representative strain of *C. neoformans*. We generated two independent *dld1*Δ mutants in the wild-type (WT) H99 background and confirmed each deletion by PCR and Illumina whole-genome sequencing (*SI Appendix*, **Fig. S7** and **Dataset S2**). Because Dld1 interconverts D-lactate and pyruvate, we first assessed growth on solid media containing D-lactate or pyruvate as sole carbon sources, with glucose as the control. Mutant growth was comparable to WT on YNB and RPMI, including at elevated temperatures (37 and 39°C) and under 5% CO_2_ (*SI Appendix*, **Fig. S8 A–F**). Mutants and WT also responded similarly to conditions expected to challenge central metabolism (methylglyoxal) or redox homeostasis, including oxidative (H_2_O_2_), nitrosative (NaNO_2_), respiratory (NaN_3_ and carboxin), and chemically induced hypoxic (CoCl_2_) stress, as well as cell wall (Congo red, caffeine, and calcofluor white), osmotic (NaCl) and calcineurin-associated (tacrolimus, FK506) stress (*SI Appendix*, **Fig. S8 A–F**). A recent pooled screen of a genome-scale deletion collection reported a modest fitness defect for a KN99α *dld1*Δ mutant under MgCl_2_ stress (250 mM in YNB at 30°C; relative fitness score −2.56) (51). However, assayed individually at 30 or 37°C on YNB with increasing MgCl_2_ concentrations, the mutants showed no clear growth defect relative to H99 (*SI Appendix*, **Fig. S8G**).

Melanization, a major virulence factor of *C. neoformans* (52), was also unaffected. WT and mutants melanized similarly on bird seed agar after YPD pre-growth under different temperature and CO_2_ conditions (*SI Appendix*, **Fig. S8H**), and on L-DOPA medium after pre-growth on glucose or D-lactate (*SI Appendix*, **Fig. S8I**).

To assess metabolic activity across a broader range of substrates and chemical conditions, we screened WT and mutants with Biolog GEN III microplates (**Dataset S4**). Only two of the 84 tests differed: glycyl-L-proline and L-serine gave robust dye-reduction signals in WT but weak or negative signals in the mutants. However, supplying these compounds as sole nitrogen sources in YCB and YNB media did not reproduce the differences at 30 or 37°C (*SI Appendix*, **Fig. S9 A–C**). Because Biolog reports reduction of a tetrazolium dye, and therefore respiratory and redox activity rather than biomass accumulation, weak signals need not translate into a growth defect.

To evaluate whether *DLD1* contributes to sexual reproduction, we performed unilateral and bilateral mating assays with two independent *dld1*Δ mutants in each of the H99 (*MAT*α) and KN99**a** (*MAT***a**) backgrounds. Bilateral crosses paired compatible *dld1*Δ *MAT*α and *dld1*Δ *MAT***a** strains, whereas unilateral crosses paired each *dld1Δ* strain with the corresponding WT strain of the opposite mating type. After 2 weeks on MS medium at room temperature (∼23°C) in the dark, both unilateral and bilateral crosses produced hyphae, basidia, and spore chains comparable to the WT H99 × KN99**a** control cross (*SI Appendix*, **Fig. S10**). Together, these results show that deletion of *DLD1* causes no detectable defect in spot-assay growth on a range of carbon and nitrogen sources, in stress tolerance, melanization, or sexual reproduction under the conditions tested.

### *DLD1* contributes to growth on D-lactate and pyruvate as sole carbon sources

Although the spot assays did not reveal clear growth differences between WT and the *dld1*Δ mutants, subtle defects might have escaped detection. We therefore followed growth kinetics in liquid defined medium (YNB) containing glucose, pyruvate, or D-lactate as the sole carbon source, counting cells daily for 6 d (**Fig. 3A–C**). On glucose no significant difference in growth was detected between the mutants and WT (area under the log_10_ growth curve, *P* ≥ 0.29, Dunnett’s test; **Fig. 3A** and **Dataset S4**), whereas on both alternative carbon sources the mutants showed reduced cumulative growth (*P* ≤ 0.0002 for D-lactate and *P* ≤ 0.013 for pyruvate; **Fig. 3B, C**). Growth on either alternative source was also substantially lower than on glucose, with D-lactate supporting the lowest final densities.

**Figure 3.**
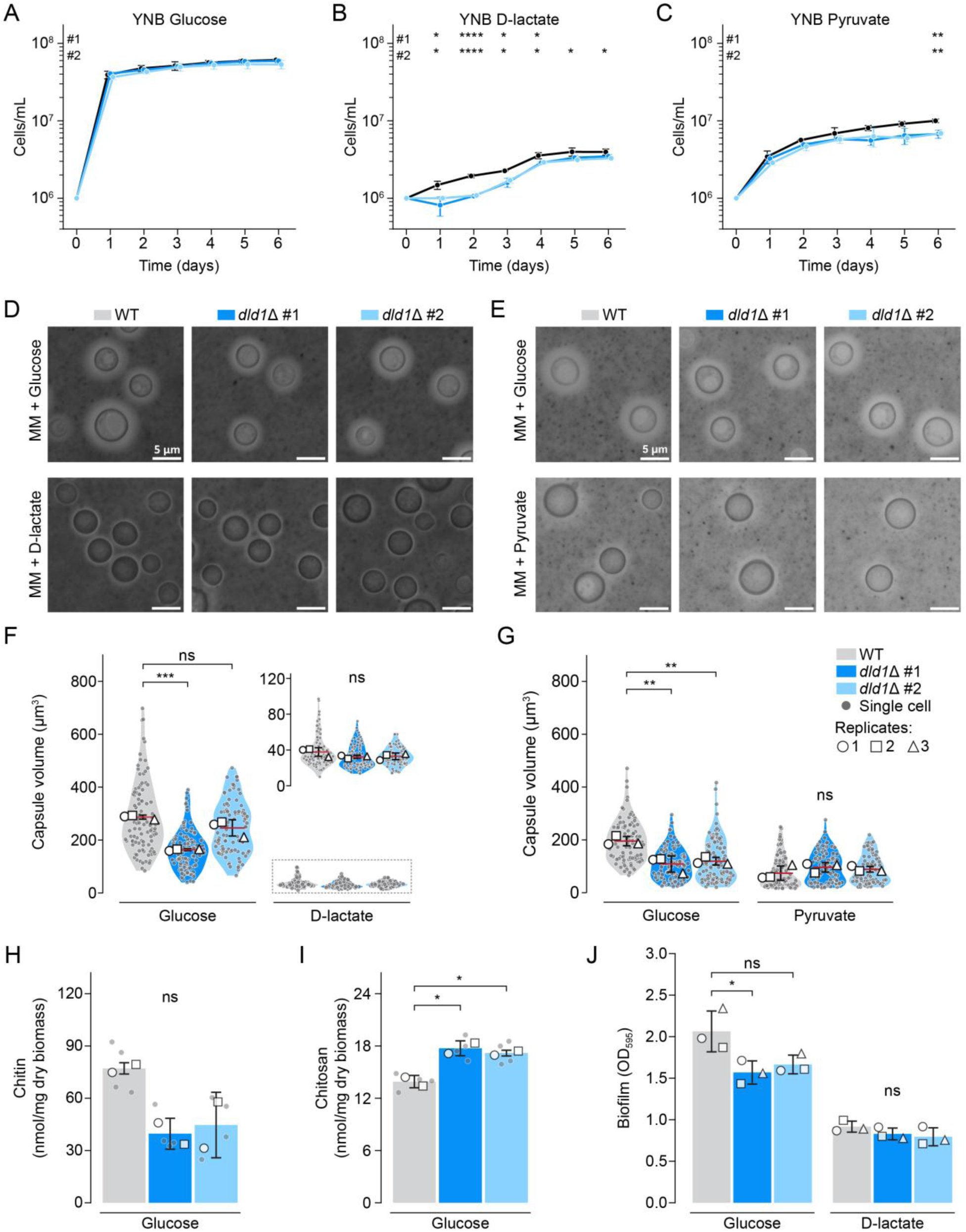
*DLD1* deletion alters growth on D-lactate and pyruvate and cell surface-associated phenotypes. **(A–C)** Growth of WT and *dld1*Δ mutants in YNB with glucose (A), D-lactate (B) or pyruvate (C), determined by daily hemocytometer counts. Values are the mean ± SD of three biological replicates (points slightly offset for clarity); day 0 is the nominal inoculum (1 × 10^6^ cells/mL). Each mutant was compared with WT at each time point by one-way ANOVA with Dunnett’s test (*n* = 3), with *P* values corrected across time points (Benjamini–Hochberg); stars show *dld1*Δ #1 (upper row) and #2 (lower row): \**P* < 0.05, \*\**P* < 0.01, \*\*\*\**P* < 0.0001. Lag, growth rate and final cell density derived from these curves are shown in *SI Appendix*, **Fig. S11**. **(D, E)** Representative India ink images of cells grown for 4 d in MM with glucose or D-lactate (D), or glucose or pyruvate (E). Scale bars, 5 µm. **(F, G)** Capsule volume of cells grown as in D and E; F and G are independent experiments. Violins and gray points show individual cells (∼100 per condition, from three biological replicates); open symbols show replicate means, and red lines and error bars the mean ± SD of replicate means. Inset in F: D-lactate data (dashed box) enlarged. Mutants were compared with WT by one-way ANOVA with Dunnett’s test on replicate means (*n* = 3): \*\**P* < 0.01, \*\*\**P* < 0.001; ns, not significant. **(H, I)** Chitin (H) and chitosan (I) per mg of dry biomass after 5 d in MM with glucose; mean ± SD of two biological replicates (gray points, technical duplicates). **(J)** Biofilm formation after 72 h in MM with glucose or D-lactate (crystal violet, OD_595_); mean ± SD of three biological replicates. In H–J, mutants were compared with WT by one-way ANOVA with Dunnett’s test (*n* = 2 in H and I, *n* = 3 in J): \**P* < 0.05; ns, not significant.

Fitting each replicate curve showed that the two substrates were limiting at different stages (*SI Appendix*, **Fig. S11A–C**). On D-lactate the mutants took about a day longer than WT to double the inoculum (3.3–3.4 versus 2.2 d; *P* ≤ 0.0003, Dunnett’s test; *SI Appendix*, **Fig. S11E**), and the deficit was largest early, reaching about 45% below WT at day 2 (**Fig. 3B**); once growing, they grew faster than WT (*SI Appendix*, **Fig. S11F**) and largely caught up, finishing at 83–88% of the WT density (*P* = 0.090 and 0.026 for *dld1*Δ #1 and #2, Dunnett’s test; *SI Appendix*, **Fig. S11G**). On pyruvate the mutants started without delay and grew at the WT rate (*P* ≥ 0.15 for both the lag and the maximum growth rate, Dunnett’s test; *SI Appendix*, **Fig. S11D** and **F**) but reached only about 68% of the WT density on day 6 (*P* ≤ 0.001, Dunnett’s test; *SI Appendix*, **Fig. S11G**). *DLD1* is therefore not essential for growth on either substrate, but its loss delays the onset of growth on D-lactate and limits the final yield on pyruvate.

To test whether these growth defects translate into a competitive disadvantage, we competed H99 WT against each *dld1*Δ mutant in minimal medium (MM) supplemented with glucose, D-lactate, or pyruvate, monitoring relative abundance over 5 d by scoring the proportion of each genotype daily after transferring 100 colonies onto NEO-selective medium (*SI Appendix*, **Fig. S12A**). In all three carbon sources the mutants remained close to parity with H99 throughout the time course, and no time point differed significantly (*P* > 0.05, one-sample *t* test with Benjamini–Hochberg correction; *SI Appendix*, **Fig. S12 B–D**). The mutant-to-WT ratio likewise showed no sustained decline in any condition (linear regression, *P* > 0.05 after Benjamini–Hochberg correction; *SI Appendix*, **Fig. S12 E–G** and **Dataset S4**). Neither growth defect therefore imposed a competitive cost detectable under these conditions.

### Loss of *DLD1* alters cell surface-associated phenotypes

The capsule is one of several major virulence factors of *C. neoformans*. Since capsule size is influenced by the carbon source available during growth (53), we investigated whether deletion of *DLD1* affected capsule formation when cells were grown on glucose, D-lactate, or pyruvate as the sole carbon source. Strains were grown in MM with the specified carbon source and stained to visualize the capsule **(Fig. 3D** and **E)**. On glucose, both mutants produced smaller capsules than WT, by 43% and 14% in a first experiment (*P* = 0.0003 and 0.060, Dunnett’s test; **Fig. 3F**) and by 44% and 39% when the assay was repeated (*P* = 0.0052 and 0.0098; **Fig. 3G**). On D-lactate and pyruvate, capsule volume did not differ significantly between mutants and WT (*P* ≥ 0.20, Dunnett’s test; **Fig. 3F** and **G**). This carbon source dependence was supported by a significant strain × carbon source interaction in both experiments (*P* = 0.0059 and 0.020, two-way ANOVA), reflecting the large drop in WT capsule volume when glucose was replaced (87% on D-lactate, 62% on pyruvate) against which the already smaller mutant capsules changed comparatively little. Loss of *DLD1* therefore reduces capsule size in a carbon source-dependent manner.

Because the cell wall serves as the scaffold for capsule formation, we next quantified two cell wall components, chitin and chitosan, that play an important role in *C. neoformans* virulence (54) (**Fig. 3H and I**; **Dataset S4**). In cells grown in MM with glucose, chitin content was lower in both mutants than in WT, by 41% and 36%, but with two biological replicates this difference did not reach significance (*P* = 0.11 and 0.15, Dunnett’s test; **Fig. 3H**). Chitosan content was increased in both mutants, by 27% and 24% (*P* = 0.018 and 0.027, Dunnett’s test; **Fig. 3I**). Loss of *DLD1* therefore appears to shift cell wall composition, particularly toward a higher chitosan content.

Biofilm formation is another virulence-associated trait of *C. neoformans* that depends, at least in part, on components of the polysaccharide capsule (55). On glucose, both mutants formed less biofilm than WT, by 24% and 19%, although only *dld1*Δ #1 reached significance (*P* = 0.024 and 0.056, Dunnett’s test; **Fig. 3J**, and **Dataset S4**). On D-lactate, no significant differences were detected (*P* = 0.39 and 0.21).

Taken together, these results indicate that loss of *DLD1* alters cell surface-associated phenotypes most clearly in glucose-grown cells, with reduced capsule volume, increased chitosan content, and a modest reduction in biofilm formation, while cells grown on D-lactate or pyruvate are largely unaffected.

### *DLD1* contributes to fungal survival following macrophage challenge in a carbon source-dependent manner

Interactions with macrophages are an important aspect of *C. neoformans* pathogenesis (56). Therefore, we investigated whether *DLD1* contributes to fungal engulfment and survival following macrophage challenge. Strains were grown in MM with glucose, D-lactate, or pyruvate as the sole carbon source and challenged with macrophages to determine the number of fungal cells engulfed per infected macrophage and fungal survival (**Fig. 4** and **Dataset S5**). Mean engulfment was higher for both mutants than for WT in every condition, by 13% to 44%, significantly so for *dld1*Δ #1 on glucose (*P* = 0.024, Dunnett’s test) and for both mutants on D-lactate (*P* = 0.021 and 0.026), but not on pyruvate (*P* = 0.50 and 0.24; **Fig. 4A**); the size of this increase did not differ between carbon sources (interaction *P* = 0.57, two-way ANOVA). Fungal survival following macrophage challenge differed. After pre-growth on D-lactate or pyruvate, both mutants survived macrophage challenge 31% to 41% less well than WT (*P* ≤ 0.00038, Dunnett’s test), whereas after pre-growth on glucose survival did not differ significantly from WT (*P* = 0.94 and 0.58; **Fig. 4B**), and here the dependence on carbon source was significant (interaction *P* < 0.0001, two-way ANOVA). The two phenotypes therefore did not track each other: on glucose the mutants showed increased mean engulfment without a detectable survival defect, indicating that the survival defect is not simply a consequence of increased uptake.

**Figure 4.**
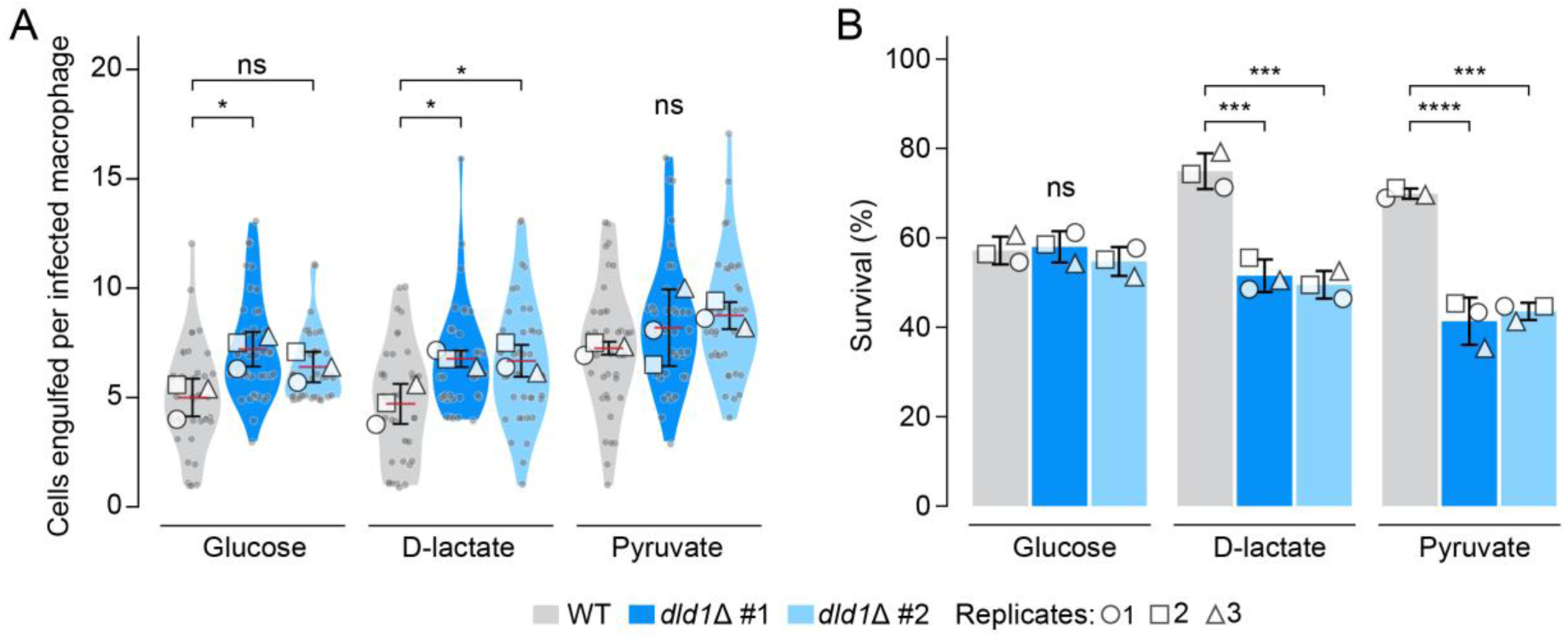
*DLD1* contributes to survival after macrophage challenge in a carbon-source-dependent manner. **(A)** Number of yeast cells engulfed per infected macrophage after 2 h co-incubation of J774A.1 macrophages with WT or *dld1*Δ strains pre-grown in MM containing glucose, D-lactate or pyruvate. Violins and gray dots represent individual infected macrophages (*n* = 40 per strain and condition, pooled from three biological replicates). **(B)** Yeast survival after macrophage challenge, expressed as CFU recovered relative to control wells without macrophages, which were pooled across the three replicates before plating, so the replicates share a common control value. In both panels, symbols represent individual biological replicates (in A, the mean number of yeast cells per infected macrophage in each replicate; in B, the survival value of each replicate). Red lines (A) and bars (B) show the mean ± SD of the three replicates. Within each carbon source, each mutant was compared with WT by one-way ANOVA followed by Dunnett’s post hoc test, with biological replicates as observations (*n* = 3). \**P* < 0.05, \*\*\**P* < 0.001, \*\*\*\**P* < 0.0001, ns, not significant.

### Deletion of *DLD1* produces no detectable virulence defect in the murine inhalation model but reduces virulence in *Galleria mellonella*

To assess whether loss of *DLD1* produces an overt virulence defect, A/J mice (seven to eight per group) were infected intranasally with YPD-grown cells of WT or either of two independent *dld1*Δ mutants. No significant difference in survival was detected between WT and mutant-infected groups (*P* = 0.55 and 0.78, log-rank test with Bonferroni correction; **Fig. 5A)**. Fungal burden was assessed on day 21 post-infection by quantifying colony-forming units (CFU) per gram of lung and brain tissue. No significant differences were observed between WT and *dld1Δ* mutants in either organ (lung *P* = 0.33 and 0.96; brain *P* = 0.72 and 0.79; Dunnett’s test on log_10_-transformed CFU; *SI Appendix,* **Fig. S13A and B**). Histopathological examination of periodic acid-Schiff (PAS)-stained sections confirmed the presence of fungal cells in both tissues, with extensive lung involvement across all groups and only a small difference between WT and mutant-infected animals (*SI Appendix*, **Fig. S13C** and **Dataset S5**). Together, these results indicate that deletion of *DLD1* produces no detectable virulence defect in this model.

**Figure 5.**
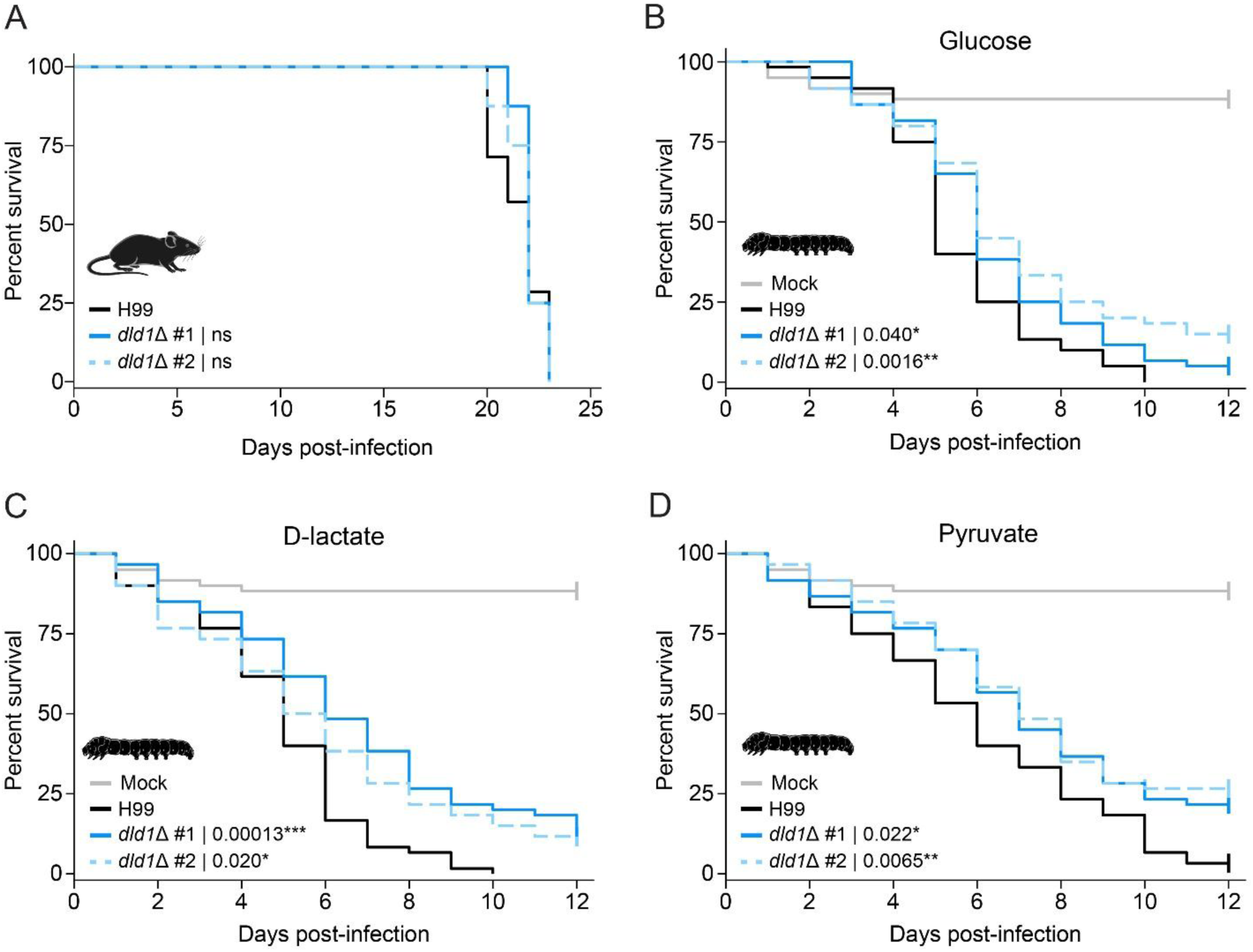
*DLD1* deletion causes no detectable virulence defect in a murine inhalation model but attenuates virulence in *Galleria mellonella* to a similar extent after pre-growth on glucose, D-lactate, or pyruvate. (A) Survival of A/J mice infected intranasally with wild-type H99 (*n* = 7) or two independent *dld1*Δ mutants (*n* = 8 each). Survival did not differ between H99 and either mutant (ns) or among the three groups (overall log-rank *P* = 0.82). (B–D) Survival of *G. mellonella* larvae infected with H99 or one of the two *dld1*Δ mutants after pre-growth in MM with (B) glucose, (C) D-lactate, or (D) pyruvate. PBS-injected larvae (Mock) served as a control for the injection procedure, are shared across panels B–D, and were not included in statistical comparisons. Data is pooled from three independent experiments with 20 larvae per strain and condition per experiment (*n* = 60 larvae per group). Tick marks indicate censored larvae. In all panels, survival was estimated by the Kaplan–Meier method, and each mutant was compared with H99 by log-rank (Mantel–Cox) test with Bonferroni correction for two comparisons. Values next to each strain are adjusted *P* values (\**P* < 0.05; \*\**P* < 0.01; \*\*\**P* < 0.001; ns, not significant).

We next turned to *Galleria mellonella*, which permits larger experimental group sizes, making it more feasible to examine the effects of different fungal pre-growth conditions on virulence (**Fig. 5B–D** and **Dataset S5**). WT and *dld1*Δ cells were pre-grown in MM supplemented with glucose, D-lactate, or pyruvate, injected into larvae (60 per group per condition), and larval survival was monitored. Both mutants were significantly attenuated under all three pre-growth conditions (*P* = 0.00013 to 0.040, log-rank test with Bonferroni correction; **Fig. 5B–D**). The overall hazard ratio for *dld1Δ* mutants relative to WT was 0.54 (95% confidence interval, 0.43 to 0.68) with no significant genotype-by-carbon-source interaction detected for either mutant (*P* = 0.46 and 0.94, Cox proportional hazards model). All six comparisons remained significant in a log-rank test stratified by biological replicate, indicating that the pooled result is not driven by a single experiment (*SI Appendix*, **Fig. S14**). Across strains, pre-growth on pyruvate was associated with slower larval killing (*P* = 0.007, log-rank test), but there was no significant evidence that the effect of *DLD1* deletion differed among pre-growth conditions. These results indicate that *DLD1* contributes to full virulence in the *G. mellonella* model, across all three carbon sources tested.

## Discussion

In this study, we characterized *DLD1*, a horizontally acquired D-lactate dehydrogenase gene restricted to the pathogenic *Cryptococcus* clade (35). Re-examination across an expanded set of genomes confirmed its presence in all sampled members of that clade at a conserved genomic position, and structural and biochemical characterization established that it encodes a *bona fide* NAD-dependent D-lactate dehydrogenase. Yet deletion of *DLD1* produced no broad defects in growth, stress tolerance, mating, or competitive fitness. Instead, the phenotypes we observed were selective, affecting growth on D-lactate and pyruvate, cell surface composition, survival following macrophage challenge, and virulence in *G. mellonella*. These phenotypes also differed in their dependence on the carbon source used during pre-growth, suggesting that Dld1 may contribute to distinct aspects of cellular physiology.

Dld1 retains the fold and catalytic residues of its bacterial NAD-dependent D-lactate dehydrogenase homologs, and the crystal structures capture the conformational changes that accompany NADH and substrate-analog binding. Kinetic analysis showed that Dld1 catalyzes both D-lactate oxidation and pyruvate reduction but is 80-fold more efficient in the reductive direction (*k*_cat_/*K*_m_ 181 versus 2.26 mM^−1^ s^−1^), with D-lactate oxidation strongly diminished at near-neutral pH. Its predicted cytosolic localization, and co-factor used, separates it from the mitochondrial enzymes that *C. neoformans* also encodes for D-lactate and pyruvate metabolism. An efficient cytosolic enzyme that reduces pyruvate while oxidizing NADH to NAD^+^ could function as a redox valve analogous to L-lactate dehydrogenase in animal cells (13, 57), providing an additional route for NAD^+^ regeneration. Because glycolysis requires a continuous supply of NAD⁺, failure to reoxidize NADH limits flux even when substrate is available. We therefore propose that the principal physiological role of Dld1 in *C. neoformans* is cytosolic NAD^+^ regeneration, with D-lactate oxidation representing an alternative reaction rather than its primary function. This is an inference from *in vitro* kinetics, and substrate availability and cofactor pools could shift the balance *in vivo*. Nevertheless, the observed growth defects on D-lactate suggest that the oxidative reaction may also contribute to Dld1 function under specific metabolic conditions. On D-lactate, the mutants begin growing roughly one day later than WT (time to first doubling 3.3–3.4 versus 2.2 d) and then grow faster and largely catch up, reaching up to 88% of the WT density. The delay followed by recovery is consistent with compensation by alternative metabolic pathways, potentially involving the mitochondrial enzymes associated with D-lactate metabolism, although their contribution remains unknown. On pyruvate, the pattern is the opposite, with normal onset and rate but a final density of about 68% of WT, potentially reflecting a limitation in redox balance or another aspect of pyruvate metabolism. Neither defect is apparent in spot assays, and neither translated into a measurable competitive disadvantage over five days, suggesting that Dld1 contributes to metabolic efficiency under specific nutritional conditions without being essential for growth, and that alternative pathways may compensate for its loss.

D-lactate oxidation may nevertheless be physiologically relevant if sufficient substrate is available. One potential source is endogenous: methylglyoxal, a reactive by-product of central carbon metabolism, is converted to D-lactate by the glutathione-dependent glyoxalase pathway (58), which operates during growth on glucose in *S. cerevisiae* (59), and may also provide a source of D-lactate in *C. neoformans*, although this pathway has not been characterized in this species. Dld1 could contribute to the subsequent metabolism of glyoxalase-derived D-lactate. However, because Dld1 would act downstream of methylglyoxal detoxification, the absence of increased methylglyoxal sensitivity in the *dld1*Δ mutants does not exclude such a role. A second potential source of D-lactate is the host, as mammalian cells produce small amounts through methylglyoxal metabolism (60). Although elevated cerebrospinal fluid lactate concentrations have been reported during cryptococcal meningitis (16), the clinical measurements reflect L-lactate, which Dld1 does not utilize, leaving D-lactate concentrations and their potential availability to the fungus unknown. Thus, while the kinetic properties of Dld1 favor pyruvate reduction, a physiological contribution to D-lactate oxidation cannot be excluded.

Beyond its metabolic effects, deletion of *DLD1* altered several cell surface-associated phenotypes, particularly in glucose-grown cells. The mutants exhibited reduced capsule volume and biofilm formation, although the latter reached statistical significance for only one mutant. Chitosan content was significantly increased in both mutants, whereas the observed reduction in chitin content was not statistically significant. Previous studies have shown that nutrient availability and metabolic conditions affect capsule formation and cell surface remodeling in *C. neoformans* (12, 53). Although the underlying mechanisms remain unknown, changes in metabolic or redox balance could indirectly influence cell wall organization or membrane homeostasis. Interestingly, our exploratory co-expression analysis identified an enrichment of lipid and sphingolipid metabolism genes among those strongly co-expressed with *DLD1*. Together, these observations raise the possibility that Dld1-associated metabolism influences processes involved in cell surface remodeling, although a direct functional relationship remains to be established.

The macrophage experiments revealed that the effects of *DLD1* deletion on fungal uptake and survival following macrophage challenge were not necessarily coupled. Capsule volume and macrophage survival showed significant strain-by-carbon-source interactions, whereas phagocytic uptake showed no significant interaction across the tested conditions. Glucose illustrates the separation. On glucose, the mutants grew at the WT rate and showed no reduction in survival following macrophage challenge, yet phagocytic uptake was increased in both, reaching significance for one. In contrast, both mutants exhibited substantially reduced survival following macrophage challenge after pre-growth on D-lactate or pyruvate, the same carbon sources on which their growth was impaired. These observations indicate that increased uptake alone is insufficient to explain the reduced survival and suggest that the physiological state established during pre-growth may influence the ability of the mutants to withstand subsequent macrophage-associated stresses. This fits what is known of cryptococcal adaptation to the intracellular environment, where metabolic and stress-response adjustments contribute to survival under these conditions (56). We therefore propose that mutants grown on D-lactate or pyruvate may enter macrophages in a metabolically compromised state that persists during macrophage challenge, whereas glucose-grown mutants may avoid this disadvantage. Capsule size also does not appear to explain these differences: it was most strongly reduced in glucose-grown mutants, in which macrophage survival was unaffected, whereas both mutants showed significantly increased uptake following D-lactate pre-growth despite no significant difference in capsule volume. This suggests that additional cell surface properties, potentially involving the observed changes in cell wall composition, may contribute to the uptake phenotype. However, the relatively small capsules produced on D-lactate, including an 87% reduction in WT capsule volume relative to glucose-grown cells, limit the interpretation of this comparison.

The differing dependence of these phenotypes on pre-growth conditions may also be relevant to the contrasting outcomes observed in the two infection models. Larval defense relies heavily on hemocyte phagocytosis and lacks an adaptive component, so *Galleria* may be particularly sensitive to alterations in fungal recognition or interactions with phagocytic cells. Both mutants were attenuated in *G. mellonella* following pre-growth on glucose, D-lactate, or pyruvate, with no significant strain-by-carbon-source interaction, indicating that this phenotype was relatively consistent across the conditions tested. Notably, attenuation was also observed after glucose pre-growth, when the mutants showed neither a growth defect nor a macrophage survival defect, although phagocytic uptake was increased. In contrast, deletion of *DLD1* produced no detectable virulence defect in the murine inhalation model, with no significant differences in mouse survival or organ fungal burden and no major histopathological differences, although the group sizes typical of this model provide limited power to detect subtle effects. This discrepancy may reflect the different inoculum preparation (standard YPD-grown cells were used in mice), as well as differences in host physiology, immune responses, or other factors not examined here. Carbon metabolism genes are broadly induced during cryptococcal infection (61), yet individual deletions often have no virulence phenotype. Isocitrate lyase, for example, is induced during rabbit meningitis, but *icl1*Δ mutants show no virulence defect in the murine or rabbit models and grow normally within macrophages (62).

The retention of *DLD1* at a conserved position throughout the pathogenic *Cryptococcus* clade, despite the relatively limited and context-dependent phenotypes observed following its deletion, raises the possibility that its acquisition in the common ancestor of these species, potentially predating their present-day associations with mammalian hosts, conferred selective advantages under conditions not fully captured by our experiments. Dld1 may contribute to metabolic flexibility in the environments occupied by *Cryptococcus*, such as plant material, soil, and avian guano (3), where interactions with other microorganisms, including amoebae and D-lactate-producing bacteria (63), could expose the fungus to fluctuating nutrient availability, oxygen levels, and redox conditions. In this context, interactions with environmental amoebae have been proposed to contribute to the evolution of cryptococcal traits that also support survival within mammalian phagocytes (64). Notably, the social amoeba *Dictyostelium discoideum* can prey on *C. neoformans* (65) and contains millimolar amounts of D-lactate (66). Although these scenarios remain speculative, they illustrate how even modest, context-dependent metabolic advantages could have contributed to the long-term retention of *DLD1* in environmental settings, with possible consequences for mammalian host interactions emerging later.

Together, our findings establish Dld1 as an NAD-dependent D-lactate dehydrogenase whose kinetic preference is for pyruvate reduction, with selective effects on *C. neoformans* metabolism, cell surface properties, and host interactions, with some depending on carbon source. The kinetic properties measured *in vitro* support a proposed principal role in cytosolic NAD^+^ regeneration through D-lactate production, although the mechanisms linking Dld1-associated metabolism to the observed phenotypes remain unresolved. More broadly, our findings illustrate how horizontally acquired metabolic genes can influence fungal physiology and host interactions in a context-dependent manner, underscoring the importance of examining their functions across diverse nutritional and ecological conditions.

## Materials and Methods

Full details are given in *SI Appendix*, Materials and Methods.

### Strains, media, and strain construction

*Cryptococcus neoformans* strains, plasmids and primers are listed in **Dataset S1**. Strains were routinely cultured on YPD at 30°C, with G418 when required. Glucose, sodium D-lactate and sodium pyruvate were supplied at either 2% (w/v) or at concentrations providing equivalent molar carbon (15, 30 and 30 mM, respectively) in YNB, or in MM. The *DLD1* coding region was replaced with a G418-resistance cassette generated by overlap-extension PCR and introduced into H99 (*MAT*α) by biolistic transformation. Two independent *dld1*Δ mutants were validated by PCR and Illumina whole-genome sequencing, and the procedure was repeated in the KN99**a** background for mating assays.

### Bioinformatic analyses

The distribution of *DLD1* (CNAG_00832) orthologs across *Cryptococcus* and *Kwoniella* was assessed from published OrthoFinder assignments and a maximum-likelihood phylogeny of 3,086 single-copy orthologs, verified by BLASTP and TBLASTN, with synteny examined in EasyFig v2.2.2. D-lactate-associated reactions were identified from KEGG and subcellular localization predicted with DeepLoc 2.1 and WoLF PSORT. Co-expression partners (score > 0.8) were taken from CryptoCEN, and Gene Ontology enrichment assessed in FungiDB by Fisher’s exact test with Benjamini–Hochberg correction.

### Protein production, enzyme kinetics, and structure determination

His_6_-tagged Dld1 and a catalytic loop-deletion variant were expressed in *E. coli* Rosetta 2 (DE3) and purified by nickel-affinity, anion-exchange and size-exclusion chromatography. Activity was measured at 340 nm as NADH consumption during pyruvate reduction (pH 8.0) and NADH production during D-lactate oxidation (pH 9.0), with 0.5 µg of enzyme per 200 µL reaction; substrate specificity, pH dependence and oxamate inhibition were also examined. Kinetic and inhibition constants were obtained by nonlinear least-squares regression in Python (SciPy) from initial rates over the first 30 s of three independent experiments, with *K*_i_ from a competitive inhibition model fitted to all oxamate series together. Dld1 was crystallized with NADH, or with NADH and oxamate, by hanging-drop vapor diffusion; data collected at Taiwan National Synchrotron Radiation Research Center beamline 05A were processed with XDS and SCALA, solved by molecular replacement from an AlphaFold model, refined in PHENIX, rebuilt in COOT and validated with MolProbity.

### Growth, competition, and phenotypic assays

Growth was followed for 6 d by daily hemocytometer counts in YNB containing each carbon source, in three independent cultures per strain. For competition assays, WT and each mutant were precultured for 48 h in MM with 0.1% glucose, mixed 1:1 (2 × 10^6^ cells/mL total) and grown for 5 d in MM with each carbon source, with mutant frequency scored daily on nonselective and G418-containing media. Capsule was induced in MM for 4 d, cells were stained with India ink, and ∼100 cells per strain and carbon source measured in Fiji. Biofilm formation (crystal violet, OD595), chitin and chitosan content (MBTH method), melanization (L-DOPA and bird seed agar), mating, and Biolog GEN III phenotypic profiling were performed as detailed in *SI Appendix*.

### Virulence assays

Phagocytosis and intracellular survival were assayed with J774A.1 macrophages co-incubated at a 3:1 yeast-to-macrophage ratio for 2 h with yeast pre-grown for 4 d in MM containing each carbon source, opsonized with monoclonal antibody 18B7 (10 μg/mL), in three biological replicates. Under a protocol approved by the Duke University Institutional Animal Care and Use Committee (protocol A098-22-05-25), five- to six-week-old A/J mice were infected intranasally with 1 × 10^5^ cells (eight per *dld1*Δ mutant, seven for WT H99, males and females in approximately equal proportion) and monitored for survival; two additional mice per strain were euthanized at 21 d post-infection for lung and brain CFU enumeration. Final-instar *Galleria mellonella* larvae (175–225 mg) were injected with 1 × 10^5^ cells in 10 μL of 1× PBS, or 1× PBS alone as a mock control, and monitored for 12 d at 30°C in three independent experiments (*n* = 60 larvae per group).

### Statistical analysis

Biological replicate means were the unit of analysis, and each mutant was compared with WT by one-way ANOVA with Dunnett’s test within each carbon source; carbon-source dependence was tested by two-way ANOVA (strain × carbon source). Growth curves were compared by mixed ANOVA with Dunnett’s tests at each time point (Benjamini–Hochberg-corrected), and competitive trends by linear regression of ln(mutant/WT). Survival was analyzed by Kaplan–Meier estimation with Bonferroni-corrected log-rank (Mantel–Cox) tests. Analyses were performed in Python; scripts and derived tables are available at Zenodo (DOI: 10.5281/zenodo.24662917).

## Data, Materials, and Software Availability

Datasets S1 to S5 contain all data supporting the findings of this study, including the raw data underlying every plot in the manuscript. Protein structural coordinates and maps have been deposited in the PDB with the following accession codes: NADH-bound Dld1 (PDB 44OW); NADH/Oxa-bound Dld1 (PDB 45JE). Sequencing data has been deposited in the NCBI Sequence Read Archive under BioProject PRJNA1569720. Scripts and derived tables for the analyses underlying the figures are available at Zenodo (DOI: 10.5281/zenodo.24662917). Strains generated in this work are available upon request.

## Acknowledgments

We thank Dr. Rebecca Bacon and the Research Animal Pathology Service at Duke University for assessment and helpful insights into the histopathology results, and Anna Floyd Averette for assistance with the murine infection experiments. We also thank Svea Holland, Kea Mucha and Meina Neumann-Schaal at the DSMZ for support with the Biolog measurements, and the X-ray beamline-05A scientists at Taiwan National Synchrotron Radiation Research Center for technical support. This work was supported by National Institutes of Health/National Institute of Allergy and Infectious Diseases grant R01 AI050113-20 awarded to J.H.; in part by NIH grants AI052733, AI152078, AI171093, U19AI189183 and HL059842 awarded to A.C.; and by NSTC-113-2311-B-039-003-MY3 and CMU115-ER-79 awarded to C.-W.C. J.H. is a Co-Director and Fellow of the CIFAR program Fungal Kingdom: Threats & Opportunities.

## References

1. E. J. Polvi, X. Li, T. R. O’Meara, M. D. Leach, L. E. Cowen, Opportunistic yeast pathogens: reservoirs, virulence mechanisms, and therapeutic strategies. Cell Mol Life Sci 72, 2261–2287 (2015).

2. R. Rajasingham, et al., The global burden of HIV-associated cryptococcal infection in adults in 2020: a modelling analysis. Lancet Infect Dis 22, 1748–1755 (2022).

3. M. A. Coelho, et al., Decoding *Cryptococcus*: from African biodiversity to worldwide prevalence. PLoS Pathog 21, e1012876 (2025).

4. A. Casadevall, Pathogenicity and virulence of *Cryptococcus neoformans* from an environmental perspective. Virulence 16, 2547090 (2025).

5. P. R. Kraus, et al., Identification of *Cryptococcus neoformans* temperature-regulated genes with a genomic-DNA microarray. Eukaryot Cell 3, 1249–1260 (2004).

6. T. R. O’Meara, J. A. Alspaugh, The *Cryptococcus neoformans* capsule: a sword and a shield. Clin Microbiol Rev 25, 387–408 (2012).

7. A. Casadevall, et al., The capsule of *Cryptococcus neoformans*. Virulence 10, 822–831 (2019).

8. D. Lee, et al., Unraveling melanin biosynthesis and signaling networks in *Cryptococcus neoformans*. mBio 10 (2019).

9. M. A. Coelho, et al., Genomic and phenotypic insights into the expanding phylogenetic landscape of the *Cryptococcus* genus. PLoS Genet 21, e1011945 (2025).

10. S. M. Brown, L. T. Campbell, J. K. Lodge, *Cryptococcus neoformans*, a fungus under stress. Curr Opin Microbiol 10, 320–325 (2007).

11. H. P. Berguson, L. W. Caulfield, M. S. Price, Influence of pathogen carbon metabolism on interactions with host immunity. Front Cell Infect Microbiol 12, 861405 (2022).

12. L. C. Ristow, E. E. Blackburn, A. J. Jezewski, X. Lin, D. J. Krysan, *Cryptococcus neoformans* adapts to host CO2 concentrations via metabolic and stress-response remodeling. PLoS Biol 24, e3003561 (2026).

13. N. S. Chandel, Glycolysis. Cold Spring Harb Perspect Biol 13 (2021).

14. M. Pohanka, D-lactic acid as a metabolite: toxicology, diagnosis, and detection. Biomed Res Int 2020, 3419034 (2020).

15. R. L. Rosa, et al., Proteomics of rat lungs infected by *Cryptococcus gattii* reveals a potential Warburg-like effect. J Proteome Res 18, 3885–3895 (2019).

16. M. Abassi, et al., Cerebrospinal fluid lactate as a prognostic marker of disease severity and mortality in cryptococcal meningitis. Clin Infect Dis 73, e3077–e3082 (2021).

17. A. Llibre, et al., Lactate cross-talk in host-pathogen interactions. Biochem J 478, 3157–3178 (2021).

18. H. Taguchi, T. Ohta, D-lactate dehydrogenase is a member of the D-isomer-specific 2-hydroxyacid dehydrogenase family. Cloning, sequencing, and expression in *Escherichia coli* of the D-lactate dehydrogenase gene of *Lactobacillus plantarum*. J Biol Chem 266, 12588–12594 (1991).

19. S. Jin, X. Chen, J. Yang, J. Ding, Lactate dehydrogenase D is a general dehydrogenase for D-2-hydroxyacids and is associated with D-lactic acidosis. Nat Commun 14, 6638 (2023).

20. F. H. Gleason, R. A. Nolan, D(-)-lactate dehydrogenase in lower fungi. Science 152, 1272–1273 (1966).

21. N. Bernard, T. Ferain, D. Garmyn, P. Hols, J. Delcour, Cloning of the D-lactate dehydrogenase gene from *Lactobacillus delbrueckii* subsp. bulgaricus by complementation in *Escherichia coli*. FEBS Lett 290, 61–64 (1991).

22. S. Kochhar, P. E. Hunziker, P. Leong-Morgenthaler, H. Hottinger, Evolutionary relationship of NAD(+)-dependent D-lactate dehydrogenase: comparison of primary structure of 2-hydroxy acid dehydrogenases. Biochem Biophys Res Commun 184, 60–66 (1992).

23. M. E. Cristescu, D. J. Innes, J. H. Stillman, T. J. Crease, D- and L-lactate dehydrogenases during invertebrate evolution. BMC Evol Biol 8, 268 (2008).

24. M. E. Cristescu, E. E. Egbosimba, Evolutionary history of D-lactate dehydrogenases: a phylogenomic perspective on functional diversity in the FAD binding oxidoreductase/transferase type 4 family. J Mol Evol 69, 276–287 (2009).

25. T. Lodi, I. Ferrero, Isolation of the *DLD* gene of *Saccharomyces cerevisiae* encoding the mitochondrial enzyme D-lactate ferricytochrome c oxidoreductase. Mol Gen Genet 238, 315–324 (1993).

26. V. Gudipati, K. Koch, W.-D. Lienhart, P. Macheroux, The flavoproteome of the yeast *Saccharomyces cerevisiae*. Biochim Biophys Acta 1844, 535–544 (2014).

27. T. Zhou, et al., The D-lactate dehydrogenase MoDLD1 is essential for growth and infection-related development in *Magnaporthe oryzae*. Environ Microbiol 19, 3938–3958 (2017).

28. D. A. Fitzpatrick, Horizontal gene transfer in fungi. FEMS Microbiol Lett 329, 1–8 (2012).

29. M. A. Coelho, C. Gonçalves, J. P. Sampaio, P. Gonçalves, Extensive intra-kingdom horizontal gene transfer converging on a fungal fructose transporter gene. PLoS Genet 9, e1003587 (2013).

30. C. Gonçalves, M. A. Coelho, M. Salema-Oom, P. Gonçalves, Stepwise functional evolution in a fungal sugar transporter family. Mol Biol Evol 33, 352–366 (2016).

31. C. Gonçalves, et al., Evidence for loss and reacquisition of alcoholic fermentation in a fructophilic yeast lineage. Elife 7 (2018).

32. C. Gonçalves, P. Gonçalves, Multilayered horizontal operon transfers from bacteria reconstruct a thiamine salvage pathway in yeasts. Proc Natl Acad Sci U S A 116, 22219–22228 (2019).

33. A. Pontes, et al., Extensive remodeling of sugar metabolism through gene loss and horizontal gene transfer in a eukaryotic lineage. BMC Biol 22, 128 (2024).

34. G. Ianiri, et al., HGT in the human and skin commensal *Malassezia*: A bacterially derived flavohemoglobin is required for NO resistance and host interaction. Proc Natl Acad Sci U S A 117, 15884–15894 (2020).

35. M. A. Coelho, et al., Comparative genomics of the closely related fungal genera *Cryptococcus and Kwoniella* reveals karyotype dynamics and suggests evolutionary mechanisms of pathogenesis. PLoS Biol 22, e3002682 (2024).

36. C.-H. Yu, et al., Landscape of gene expression variation of natural isolates of *Cryptococcus neoformans* in response to biologically relevant stresses. Microb Genom 6 (2020).

37. C.-H. Yu, et al., Gene expression of diverse *Cryptococcus* isolates during infection of the human central nervous system. mBio 12, e0231321 (2021).

38. B. J. Chadwick, et al., Microevolution of *Cryptococcus neoformans* in high CO_2_ converges on mutations isolated from patients with relapsed cryptococcosis. Cell Rep 44, 115349 (2025).

39. M. A. Coelho, et al., The complex evolution and genomic dynamics of mating-type loci in *Cryptococcus* and *Kwoniella*. PLoS Biol 23, e3003417 (2025).

40. M. Kanehisa, M. Furumichi, Y. Sato, Y. Matsuura, M. Ishiguro-Watanabe, KEGG: biological systems database as a model of the real world. Nucleic Acids Res 53, D672–D677 (2025).

41. P. Horton, et al., WoLF PSORT: protein localization predictor. Nucleic Acids Res 35, W585–587 (2007).

42. M. T. Ødum, et al., DeepLoc 2.1: multi-label membrane protein type prediction using protein language models. Nucleic Acids Res 52, W215–W220 (2024).

43. M. J. O’Meara, et al., CryptoCEN: A co-expression network for *Cryptococcus neoformans* reveals novel proteins involved in DNA damage repair. PLoS Genet 20, e1011158 (2024).

44. A. Razeto, et al., Domain closure, substrate specificity and catalysis of D-lactate dehydrogenase from *Lactobacillus bulgaricus*. J Mol Biol 318, 109–119 (2002).

45. N. Furukawa, A. Miyanaga, M. Nakajima, H. Taguchi, Structural basis of sequential allosteric transitions in tetrameric d-lactate dehydrogenases from three gram-negative bacteria. Biochemistry 57, 5388–5406 (2018).

46. S. Kochhar, et al., Roles of his205, his296, his303 and Asp259 in catalysis by NAD+-specific D-lactate dehydrogenase. Eur J Biochem 267, 1633–1639 (2000).

47. S. Kochhar, N. Chuard, H. Hottinger, Glutamate 264 modulates the pH dependence of the NAD(+)-dependent D-lactate dehydrogenase. J Biol Chem 267, 20298–20301 (1992).

48. H. Taguchi, T. Ohta, Histidine 296 is essential for the catalysis in *Lactobacillus plantarum* D-lactate dehydrogenase. J Biol Chem 268, 18030–18034 (1993).

49. H. Taguchi, T. Ohta, Essential role of arginine 235 in the substrate-binding of *Lactobacillus plantarum* D-lactate dehydrogenase. J Biochem 115, 930–936 (1994).

50. H. Taguchi, T. Ohta, H. Matsuzawa, Involvement of Glu-264 and Arg-235 in the essential interaction between the catalytic imidazole and substrate for the D-lactate dehydrogenase catalysis. J Biochem 122, 802–809 (1997).

51. M. J. Boucher, et al., Phenotypic landscape of an invasive fungal pathogen reveals its unique biology. Cell 188, 4003–4024.e24 (2025).

52. E. Camacho, et al., N-acetylglucosamine affects *Cryptococcus neoformans* cell-wall composition and melanin architecture. Microbiology (Reading) 163, 1540–1556 (2017).

53. E. Bedford, et al., Carbon starvation induces coincident capsule and cell wall remodeling in *Cryptococcus neoformans*. mBio 17, e0370125 (2026).

54. R. Upadhya, W. C. Lam, C. R. Hole, J. G. Vasselli, J. K. Lodge, Cell wall composition in *Cryptococcus neoformans* is media dependent and alters host response, inducing protective immunity. Front Fungal Biol 4, 1183291 (2023).

55. L. R. Martinez, A. Casadevall, Specific antibody can prevent fungal biofilm formation and this effect correlates with protective efficacy. Infect Immun 73, 6350–6362 (2005).

56. K.-W. Jung, S.-H. Lee, K.-T. Lee, Y.-S. Bahn, Sensing and responding to host-derived stress signals: lessons from fungal meningitis pathogen. Curr Opin Microbiol 80, 102514 (2024).

57. A. M. Hosios, M. G. Vander Heiden, The redox requirements of proliferating mammalian cells. J Biol Chem 293, 7490–7498 (2018).

58. Y. Inoue, K. Maeta, W. Nomura, Glyoxalase system in yeasts: structure, function, and physiology. Semin Cell Dev Biol 22, 278–284 (2011).

59. A. M. Martins, C. A. Cordeiro, A. M. Ponces Freire, In situ analysis of methylglyoxal metabolism in *Saccharomyces cerevisiae*. FEBS Lett 499, 41–44 (2001).

60. J. B. Ewaschuk, J. M. Naylor, G. A. Zello, D-lactate in human and ruminant metabolism. J Nutr 135, 1619–1625 (2005).

61. G. Hu, P.-Y. Cheng, A. Sham, J. R. Perfect, J. W. Kronstad, Metabolic adaptation in *Cryptococcus neoformans* during early murine pulmonary infection. Mol Microbiol 69, 1456–1475 (2008).

62. T. H. Rude, D. L. Toffaletti, G. M. Cox, J. R. Perfect, Relationship of the glyoxylate pathway to the pathogenesis of *Cryptococcus neoformans*. Infect Immun 70, 5684–5694 (2002).

63. F. George, et al., Occurrence and dynamism of lactic acid bacteria in distinct ecological niches: a multifaceted functional health perspective. Front Microbiol 9, 2899 (2018).

64. J. N. Steenbergen, H. A. Shuman, A. Casadevall, *Cryptococcus neoformans* interactions with amoebae suggest an explanation for its virulence and intracellular pathogenic strategy in macrophages. Proc Natl Acad Sci U S A 98, 15245–15250 (2001).

65. J. N. Steenbergen, J. D. Nosanchuk, S. D. Malliaris, A. Casadevall, *Cryptococcus neoformans* virulence is enhanced after growth in the genetically malleable host *Dictyostelium discoideum*. Infect Immun 71, 4862–4872 (2003).

66. E. Schachner, H. J. Aschhoff, H. Kersten, Specific changes in lactate levels, lactate dehydrogenase patterns and cytochrome b559 in *Dictyostelium discoideum* caused by queuine. Eur J Biochem 139, 481–487 (1984).

