## Supplemental data for "A horizontally acquired D-lactate dehydrogenase influences metabolism and host-associated phenotypes in *Cryptococcus neoformans*"

**Email:** marychang0820@mail.cmu.edu.tw, acasade1@jhu.edu, and heitm001@duke.edu


**This PDF file includes:**

Supplemental Materials and Methods
Figures S1 to S14
Table S1 to S3
Legends for Datasets S1 to S5
SI References

**Other supporting materials for this manuscript include the following:**

Datasets S1 to S5

### Extended Materials and Methods

**Strains, media, and general growth conditions.** *Cryptococcus neoformans* strains used or generated in this study are listed in **Dataset S2**. Strains were maintained as 20% glycerol stocks at −80°C and routinely cultured at 30 °C on yeast extract-peptone-dextrose (YPD) medium containing 1% (w/v) yeast extract, 2% (w/v) Bacto Peptone, and 2% (w/v) glucose with G418 (geneticin, 200 µg/mL) added when required. Phenotypic assays were performed using the following media: yeast nitrogen base (YNB) medium without amino acids (1.7 g/L YNB base, 40 mM ammonium sulfate, pH 5.5), supplemented with 2% (111 mM) glucose or alternative carbon sources, including sodium D-lactate and sodium pyruvate; minimal medium (MM) containing 15 mM glucose, 13 mM glycine, 10 mM $MgSO_4$, 29.4 mM $KH_2PO_4$, and 0.3 µM thiamine (pH 4.5); RPMI-1640 medium (Sigma); and bird seed agar containing 70 g/L ground bird seed, 0.1% glucose, and 0.05% Tween-20. Alternative carbon sources were supplied at the concentrations indicated for each assay. Media used to assess oxidative, nitrosative, mitochondrial, cell wall, osmotic, antifungal, and hypoxia-associated stress responses were prepared as previously described (1). All solid media contained 2% agar. For spot assays, unless otherwise specified, wild-type (WT) and mutant strains were cultured in YPD for 2 d at 30°C with rotation at 70 rpm. Cells were collected by centrifugation at 4,000 rpm for 5 min, washed twice with sterile 1× phosphate-buffered saline (PBS, pH 7.0), and resuspended to an $OD_{600\ nm}$ of 2.0. Five to six sequential tenfold dilutions were prepared, as indicated for each assay, before spotting onto the appropriate agar medium. *Escherichia coli* TOP10 cells (Invitrogen) were grown at 37°C in FB liquid medium (25 g/L tryptone, 7.5 g/L yeast extract, 1 g/L glucose, 6 g/L NaCl, and 50 mM Tris-HCl, pH 7.6) or YT solid medium (0.8% tryptone, 0.5% yeast extract, and 0.5% NaCl), supplemented with ampicillin (100 µg/mL).

**Comparative genomic analysis, metabolic annotation, and predicted subcellular localization.** The phylogenetic distribution and genomic context of the putative D-lactate dehydrogenase (*DLD1*; CNAG_00832 in *C. neoformans* H99) were re-examined using an expanded dataset of *Cryptococcus* and *Kwoniella* genomes, including newly described species and additional genomes from pathogenic *Cryptococcus* species (2, 3). Phylogenetic relationships were obtained from a previously reported maximum-likelihood phylogeny based on 3,086 single-copy orthologous genes (2), with species names updated to reflect current taxonomic descriptions (3). *DLD1* orthologs were identified from previously generated OrthoFinder assignments (2) and verified by BLASTP. TBLASTN searches of genome assemblies were performed to assess apparent gene absences. For synteny analysis, the *DLD1* locus and approximately 15 kb of flanking sequence on each side were extracted from annotated genome assemblies and compared using EasyFig v2.2.2. To investigate the metabolic context of *DLD1*, pathway and enzyme annotations were examined using the Kyoto Encyclopedia of Genes and Genomes (KEGG) PATHWAY and ENZYME databases (4). The *C. neoformans* H99 pyruvate metabolism pathway (cng00620) was examined to identify D-lactate/pyruvate-associated reactions and their corresponding gene annotations.

Predicted subcellular localization of Dld1 and three additional proteins annotated in KEGG as being associated with D-lactate/pyruvate metabolism (CNAG_01485, CNAG_02664, and CNAG_03676) was assessed using DeepLoc 2.1 (5) and WoLF PSORT (6). DeepLoc 2.1 predictions of mitochondrial transit peptides were also examined (**Dataset S1**).

**Co-expression and Gene Ontology enrichment analysis.** To explore potential functional associations of *DLD1* (CNAG_00832), we retrieved the pairwise co-expression scores from the CryptoCEN dataset (7). Because co-expression pairs in this dataset are undirected, records containing CNAG_00832 in either gene-pair column were combined, and duplicate partner genes were removed. Unique co-expression partners with scores greater than 0.8 were retained, excluding genes annotated only as “hypothetical protein” or “unspecified product” (**Dataset S1**). Gene Ontology (GO) enrichment analysis was performed using the FungiDB GO enrichment tool (accessed July 2026), with *C. neoformans* H99 as the reference organism. The analysis was restricted to the Biological Process ontology and included both computed and curated GO annotations. The default FungiDB background gene set and enrichment settings were used, including a Fisher's exact test *P*-value cutoff of 0.05 for initial GO term reporting. Benjamini–Hochberg correction was applied and GO terms with adjusted *P* values below 0.05 were considered significant. The complete FungiDB output is provided in **Dataset S1**.

**Molecular cloning, expression and purification of Dld1.** The *DLD1* coding sequence was synthesized and cloned into a pET-3a expression vector (Novagen, MDBio, Inc.) harboring a *lac* promoter, and an in-frame N-terminal $His_6$ tag for nickel affinity column purification. A catalytic-loop deletion variant (ΔGly266–Asp280) was generated by deletion PCR using primers MC1 and MC2 (**Dataset S2**). The wild-type and loop-deletion constructs were separately transformed into *E. coli* Rosetta 2 (DE3) cells. Cultures were grown in LB medium containing 50 µg/mL ampicillin to an optical density at 600 nm ($OD_{600}$) of 0.7. Protein expression was induced with 0.2 mM isopropyl β-D-1-thiogalactopyranoside (IPTG), followed by incubation at 16 °C with shaking at 180 rpm for 16–20 h. Cells were harvested and resuspended in buffer A, containing 20 mM Tris-HCl (pH 7.5), 150 mM NaCl, 5 mM β-mercaptoethanol, and 1 mM phenylmethylsulfonyl fluoride (PMSF). Cells were lysed using a homogenizer (NanoLyzer-N2, GOGENE corporation), and the lysate was clarified by centrifugation at 20,000 rpm for 30 min at 4°C. The supernatant was loaded onto a column packed with Ni-Sepharose resin (Cytiva), pre-equilibrated with buffer A. The sample-loaded resin was washed with buffer A supplemented with 35 mM imidazole and 500 mM NaCl, followed by buffer A alone to reduce the salt concentration. Bound proteins were eluted with buffer A supplemented with 0.3 M imidazole and 10% glycerol. The eluted proteins were buffer-exchanged overnight at 4°C into buffer B, containing 20 mM Tris-HCl (pH 8.0) and 50 mM NaCl. The sample was then loaded into a 1-mL HiTrap Q-FF anion-exchange column (Cytiva) pre-equilibrated with buffer B. The column was then washed with a NaCl gradient (0% to 40%) of buffer C, containing Tris-HCl (pH 8.0) and 500 mM NaCl, over 10 column volumes, followed by protein elution with a NaCl gradient (40% to 100%) of buffer C, over 50 column volumes. The collected protein fraction was further purified by size-exclusion chromatography on a Superdex 200 Increase 10/300 column (Cytiva) pre-equilibrated with a buffer containing 50 mM MOPS (pH 7.5), 150 mM NaCl, and 10% glycerol. Protein purity was assessed by 10% SDS–PAGE, and protein identity was confirmed with mass spectrometry (**Dataset S3**). The protein concentration of Dld1 was determined using a BioDrop DUO+ microvolume spectrophotometer at 280 nm, with a theoretical extinction coefficient of 20,400 $M^{-1}$ $cm^{-1}$.

**Enzyme activity assays.** The catalytic activity of Dld1 was examined for two reactions, pyruvate reduction and D-lactate oxidation, by monitoring NADH consumption and production, respectively, as changes in absorbance at 340 nm ($A_{340}$) in a 96-well plate reader (BioTek). Control reactions were conducted to assess the requirement for individual reaction components and the substrate specificity of Dld1 (**Fig. S6A–C** and **F**). To determine the optimal pH conditions of both reactions, Dld1 activity was measured at 30°C in 50 mM sodium acetate buffer (pH 4.0 to 5.0), 50 mM MOPS buffer (pH 6.0 to 7.0), 50 mM HEPES (pH 8.0), and 50 mM glycine (pH 9.0 to 11.0) (**Fig. S6D** and **E**). For pyruvate reduction, 200-μL reactions contained 50 mM HEPES (pH 8.0), 0.5 mM NADH, and 0–5 mM sodium pyruvate. Reactions were initiated by adding 0.5 μg of purified Dld1. For D-lactate oxidation, 200-μL reactions contained 50 mM glycine (pH 9.0), 5 mM $NAD^+$, and 0–350 mM D-lactic acid. L-lactic acid was also tested to assess substrate specificity. For oxamate inhibition assays, 200-μL reactions contained 0.5 mM NADH, 2.5 mM pyruvate, and 0–60 mM oxamate in 50 mM HEPES (pH 8.0) buffer. To determine the inhibition constant ($K_i$), additional assays were performed in the same buffer with varying sodium pyruvate concentrations (0–4 mM) at four oxamate concentrations (0, 20, 40 and 60 mM). One unit of activity was defined as the amount of enzyme catalyzing the oxidation of 1 μmol of NADH or the reduction of 1 μmol of $NAD^+$ per min. All enzyme activity assays were performed as three independent experiments, each with freshly prepared reagents, on the same day. A NADH standard curve was generated to relate $A_{340}$ to NADH concentration and confirmed linearity under the assay conditions. Initial reaction rates were determined from the change in $A_{340}$ over the first 30 s of each reaction (readings at 0 and 30 s). The $A_{340}$ measurements were converted to rates of NADH consumption or production using the NADH standard curve measured under the corresponding assay conditions (0.0028 $A_{340}$ per μM NADH), with background correction for the NADH-consuming assays (pyruvate reduction and oxamate inhibition) by subtraction of the rate of the no-substrate control, and used to establish kinetic curves and calculate kinetic parameters. The values for $V_{max}$ and $K_m$ (Michaelis constant) were determined by varying the concentration of one substrate with another substrate held constant at a saturating level. Michaelis–Menten analyses were performed on the mean rates of the three experiments over 0.125–4 mM pyruvate or 10–300 mM D-lactate, with the highest concentration tested in each series (5 mM pyruvate and 350 mM D-lactate) excluded from nonlinear regression. For pH dependence, rates were calculated over the first 60 s (pyruvate reduction) or 300 s (D-lactate oxidation) and expressed relative to the most active condition in each experiment; negative rates ($A_{340}$ drift below baseline) were set to zero. All data analysis, including the calculation of $K_m$, $V_{max}$ and $IC_{50}$ values, was performed by least-squares nonlinear regression in Python (version 3.13; SciPy, version 1.18). The catalytic constant $k_{cat}$ was calculated with the equation:

$$k_{\text{cat}} = \frac{V_{\text{max}}}{[\text{E}]_{\text{t}}}$$

where $[\text{E}]_t$ represents the total molar concentration of active enzyme sites, calculated from a monomer molecular mass of 38.7 kDa. $IC_{50}$ values were determined from a variable-slope dose-response curve fitted to the rates of individual reactions, with the bottom plateau fixed at zero and the top plateau fixed at the mean rate without oxamate. $K_i$ was determined by fitting a competitive inhibition model to all four oxamate series together (individual reactions, 0.5–4 mM pyruvate):

$$v = \frac{V_{\text{max}}[\text{S}]}{K_{\text{m}}\left(1 + \frac{[\text{I}]}{K_{\text{i}}}\right) + [\text{S}]}$$

where $v$ is the initial rate, [S] and [I] are the pyruvate and oxamate concentrations, $V_{max}$ and $K_m$ are the maximal rate and Michaelis constant for pyruvate estimated in the same fit, and $K_i$ is the inhibition constant. Kinetic parameters are reported as fitted values ± standard error (SE) from nonlinear regression; the SE of $k_{cat}/K_m$ was derived from the covariance of $V_{max}$ and $K_m$. In the figures, data points represent the mean of three independent experiments, with error bars indicating the minimum and maximum observed values. Raw absorbance readings, NADH standard curves, and no-substrate controls for all assays described above are provided in **Dataset S3** and the analysis scripts are available on Zenodo (DOI: 10.5281/zenodo.24662917).

**Crystallization, data collection and structure determination of Dld1.** Peak fractions containing the purified Dld1 from gel filtration chromatography were pooled together and concentrated to 8 mg/mL. Protein samples were mixed with 2 mM NADH (Sigma-Aldrich) and kept on ice for at least 1 h before crystallization experiment. Crystallization was performed by the hanging-drop vapor-diffusion method at 25°C. Previously reported crystallization conditions for bacterial DLDHs (8) were used as a starting point. Crystals of the Dld1–NADH complex were grown from a 1:1 mixture of protein and reservoir solutions, the latter containing 100 mM MES-NaOH buffer (pH 6.0) and 1.26 M ammonium sulfate. Crystals for ternary complex with NADH and oxamate bound were grown from a 1:1 mixture of protein solution (8 mg/mL Dld1, 2 mM NADH, and 25 mM oxamate) and reservoir solution containing 100 mM sodium acetate buffer (pH 5.0) and 4% PEG 4000. Crystals were cryoprotected by transfer into their respective mother liquors supplemented with 25% glycerol, mounted in LithoLoops (Molecular Dimensions Ltd.), and flash-frozen in liquid nitrogen. The X-ray diffraction data were collected at the National Synchrotron Radiation Research Center beamline 05A (Hsinchu, Taiwan), processed and scaled using *XDS* (9), and SCALA (10), respectively. Molecular replacement was carried out using Phaser in PHENIX (11), with an AlphaFold-predicted model as the initial search model (12). Refinement was carried out using PHENIX and iterative cycles of manual building in *Coot* (13). Several iterations of refinement and modeling were completed until refinement statistics converged. The final model was validated by MolProbity (14). Structures were visualized and rendered in

PyMOL (version 3.1.6.1; Schrödinger). Detailed data-processing, model-refinement, and validation statistics are provided in **Table S1**, and the full wwPDB validation reports in **Dataset S3**.

**Construction and validation of *dld1*Δ deletion strains.** To generate the *dld1*Δ deletion mutants, the *DLD1* (CNAG_00832) open reading frame was replaced with a deletion construct containing a neomycin-resistant (*NEO*) cassette, flanked by approximately 1 kb of homologous sequence upstream and downstream of the gene. The *NEO* resistance cassette was amplified from plasmid pJAF1 (15), and the 5′ and 3′ flanking regions of *DLD1* were amplified from H99 genomic DNA. The complete deletion construct was assembled by overlap-extension PCR (16) using primers containing overlapping homology regions. Equimolar amounts of the *NEO* cassette and the 5′ and 3′ flanking fragments were combined in the assembly reaction, with each fragment added at a final amount of 0.1 pmol. All PCR amplification and assembly reactions were performed using Platinum SuperFi DNA Polymerase (Invitrogen). The assembled deletion construct was purified with QIAGEN gel extraction kit and ligated into linearized plasmid pJET1.2/blunt (Thermo Scientific). The ligation mixture was transformed into *E. coli* TOP10 cells according to the manufacturer’s instructions. Three ampicillin-resistant colonies were selected on YT medium and grown overnight in FB medium containing ampicillin at 37°C. Plasmids were purified using QIAprep Spin Miniprep kit (QIAGEN) and subject to Oxford Nanopore sequencing to verify the deletion construct sequence. A TOP10 strain containing the sequence-verified plasmid pMP08 was retained for maintenance of the deletion construct. The deletion construct was amplified from pMP08 and introduced into *C. neoformans* H99 (*MAT*α) or KN99a (*MAT***a**) cells by biolistic transformation, as previously described (17). Transformants were selected on YPD medium containing G418. Correct replacement of the *DLD1* locus was assessed by PCR using primer pairs targeting the internal region of *DLD1* (expected to be absent in deletion mutants), the 5’ and 3’ integration junctions, and the entire modified locus, including adjacent genomic regions. Two independent H99-derived mutants (*dld1*Δ #1 and *dld1*Δ #2) showing the expected PCR amplification patterns were selected for Illumina whole-genome sequencing to further confirm deletion of *DLD1*. Genomic DNA from both mutants was sequenced on an Illumina NextSeq 2000 (2 × 301 bp paired-end reads), and an H99 WT control was sequenced separately on an Illumina HiSeq 4000 (2 × 151 bp paired-end reads). Reads were trimmed with fastp v1.0.1 and aligned to the *C. neoformans* H99 reference assembly (GCA_000149245.3) with Snippy v4.6.0. Both mutants showed no read coverage across the *DLD1* open reading frame, with normal coverage in the control and flanking regions of all strains. The same deletion strategy was employed to generate *dld1*Δ mutants in the KN99**a** background for bilateral mating assays. All primers and plasmids used are listed in **Dataset S2**.

**Biolog screening.** Phenotypic profiling was performed using Biolog GEN III MicroPlates (Biolog Inc., Hayward, CA, USA). Strains were suspended in Inoculating Fluid B (IF-B, Biolog Inc.) according to the manufacturer’s instructions to achieve the target cell density. Each well of the 96-well microplate was subsequently inoculated with the cell suspension. To accommodate slow fungal growth, plates were subjected to an extended incubation period of two weeks at 25°C under aerobic conditions and in the dark. Endpoint absorbance measurements were performed using a Tecan Spark multimode plate reader (Tecan Group Ltd., Männedorf, Switzerland) controlled by SparkControl software. Dual-wavelength data were acquired in single-point mode at 590 and 750 nm, utilizing 10 flashes per well and a 50 ms settle time. The phenotypic profiles of the two *dld1*Δ mutants were benchmarked against the previously published metabolic WT profile (3), and with the parental WT strain assayed in parallel as an internal control. Final phenotypic profiles were determined from the net absorbance values ($OD_{590}$ - $OD_{750}$) to correct for background turbidity. To determine whether differences in Biolog metabolic activity signals for glycyl-L-proline and L-serine corresponded to growth defects when these compounds were supplied as sole nitrogen sources, strains were tested by spot assays on YCB and YNB medium (without amino acids and without ammonium sulfate) with 2% glucose. Ammonium sulfate, glycyl-L-proline, or L-serine was supplied at 37.8, 37.8, or 75.7 mM, respectively, to provide equivalent amounts of nitrogen across conditions. Plates were incubated at 30°C or 37°C for 3 d. Phenotypic profiles for all substrates are provided in **Dataset S4**.

**Competition assays between WT and *dld1*Δ mutants.** Competition assays were performed to compare the relative fitness of WT H99 and two independent *dld1*Δ deletion mutants under defined carbon-source conditions. Strains were streaked from −80°C stocks onto YPD or YPD supplemented with G418, as appropriate, and incubated for 2 d at 30°C. Single colonies were then used to inoculate 25 mL of MM containing 0.1% glucose (starvation medium) and incubated for 48 h at 30°C with shaking at 200 rpm. Cells were washed twice in 1× PBS, counted, and examined by methylene blue staining to assess general viability. Because glucose, sodium D-lactate, and pyruvate differ in carbon content per molecule, media were supplemented with concentrations providing equivalent molar amounts of carbon (15 mM glucose, 30 mM sodium D-lactate, or 30 mM pyruvate as the sole carbon source). Competition cultures were initiated by mixing H99 with either *dld1*Δ #1 or *dld1*Δ #2 at a 1:1 ratio ($1 \times 10^6$ cells/mL of each strain; $2 \times 10^6$ cells/mL in total) in 10 mL of test medium in 50 mL conical flasks. Each WT–mutant competition was performed in three independent replicate cultures, incubated at 30°C with shaking at 200 rpm for 5 d. At day 0 and daily thereafter, a 20 µL aliquot was collected from each culture, serially diluted, and plated on YPD agar. After incubation for 48 h at 30°C, 100 individual colonies from each replicate culture were transferred onto selective YPD containing G418 to distinguish resistant mutants from WT cells. Selection plates were incubated for 24 h at 30°C, and colonies showing growth were counted. The mutant frequency was calculated as the percentage of these 100 colonies that grew on selective medium. Day 0 was sampled immediately after mixing, before growth in competition medium, and is reported as the observed inoculum frequency. Because the day-0 mutant frequencies fell consistently below the 50% expected from the 1:1 mixing ratio, indicating that this sample reflects the plateable composition of the starved inoculum rather than that of the competing population, day 0 was retained in the figures but excluded from the statistical analyses. As the first time point, it also exerts disproportionate leverage on a fitted slope. Day 1 was therefore used as the reference for subsequent comparisons and as the first time point for regression analyses. Competitive trends were estimated by linear regression of ln(mutant/WT) on time from day 1 onward, with 0.5 added to both colony counts before the log. Mutant frequency at each later day was compared with pooled day-1 mutant frequency by a two-sided one-sample $t$ test on the three replicate cultures. $P$ values were adjusted by the Benjamini–Hochberg procedure, across the six strain × carbon source comparisons for the slopes and across all 24 comparisons for the per-day tests. Raw colony counts are provided in **Dataset S4** and fitted slopes with and without day 0 are available in Zenodo (DOI: 10.5281/zenodo.24662917).

**Growth assays in defined carbon-source conditions.** Strains were streaked onto YPD plates, supplemented with G418 (geneticin) when required, and incubated for 2 d at 30°C. Single colonies were used to inoculate 4 mL of YPD in 13-mL round-bottom tubes, followed by incubation for 2 d at 30°C on a rotating wheel. Cells were harvested and washed twice with phosphate-buffered saline (1× PBS, pH 7.0) by centrifugation for 2 min at 2,300 × *g*. Cell density was determined with a hemocytometer (Marienfeld, Lauda-Königshofen, Germany) and an Olympus BX40 microscope (Olympus, Hachioji, Japan) at 40× magnification. For growth kinetic assays, 4 mL of YNB containing 2% (111 mM) of the indicated carbon source was inoculated at an initial density of $1 \times 10^6$ cells/mL in three independent cultures per strain and carbon source, and incubated at 30°C with shaking at 150 rpm. Growth was monitored daily for 6 d by collecting aliquots from each culture and determining cell density by hemocytometer counting, in duplicate for glucose and D-lactate and as single counts for pyruvate. Cell densities were averaged within each biological replicate, and each mutant was compared with WT at each time point by one-way ANOVA with Dunnett’s test, with $P$ values corrected across time points by the Benjamini–Hochberg procedure. The overall effect of strain across the time course was tested by two-way mixed ANOVA on $\log_{10}$-transformed densities (strain × time). Individual replicate curves were summarized by the time to first doubling of the inoculum, the day-6 cell density, and a modified Gompertz fit giving the lag time and maximum specific growth rate; these parameters were compared with WT by one-way ANOVA with Dunnett’s test (**Fig. S11**). Day 0 was the nominal inoculum density rather than a measurement and was excluded from all statistical tests. Daily cell counts for each replicate culture are provided in **Dataset S4**.

**Capsule induction and quantification.** To induce capsule formation, yeast cells were cultured in MM supplemented with the indicated carbon sources for 4 d at 30°C. Approximately $4 \times 10^6$ cells were suspended in India ink and imaged at 100× magnification. Cell body diameters and total diameters, including the polysaccharide capsule, were measured with Fiji software (18). Cell body and total cell-plus-capsule volumes were calculated assuming spherical geometry ($V = 4/3\ \pi r^3$, with $r$ = diameter/2). Capsule volume was calculated by subtracting the cell body volume from the total cell-plus-capsule volume. Approximately 100 cells were measured per strain and carbon source, distributed across three independent biological replicates (25 to 43 cells per replicate). Glucose and D-lactate (**Fig. 3F**) and glucose and pyruvate (**Fig. 3G**) were assayed as two independent experiments performed at different times, each with its own glucose control, medium preparation and imaging session. Capsule volumes were averaged within each biological replicate ($n = 3$), and each mutant was compared with WT within each carbon source by one-way ANOVA with Dunnett’s test. Because capsule volume varies up to eightfold between carbon sources and its spread scales with the mean, comparisons across carbon sources used $\log_{10}$-transformed replicate means: effects of carbon source within each strain were tested by paired $t$ test with Bonferroni correction for the three strains, and carbon-source dependence of the mutant phenotype by two-way ANOVA (strain × carbon source) with biological replicate as a blocking factor. The two experiments were analyzed separately because their glucose controls differed in absolute capsule volume. Capsule volume measurements for each replicate are provided in **Dataset S4.**

**Biofilm formation.** For the biofilm formation assay (19), $1 \times 10^6$ cells previously grown on YPD were transferred to a polystyrene 96-well plate (Corning) in 200 µL of PBS. After 1.5 h of adhesion, PBS was removed and replaced with 200 µL of fresh MM containing glucose or D-lactate. Plates were incubated for 72 h at 30°C, washed with PBS, and air-dried for 45 min at room temperature. Biofilms were stained with 110 µL of 0.4% crystal violet for 45 min, washed four times with PBS, and de-stained with 110 µL of 95% ethanol for 45 min. The ethanol solution was diluted 1:2, and 100 µL was transferred to a new plate; absorbance was measured at 595 nm on a SpectraMax iD5e plate reader. Three independent biological replicates were assayed. Each mutant was compared with WT within each carbon source by one-way ANOVA with Dunnett’s test on biological replicate values. Absorbance values for each replicate are provided in **Dataset S4**.

**Chitin and chitosan quantification.** Strains were inoculated at $1 \times 10^6$ cells/mL in a 250 mL flask containing 50 mL of MM (glucose) and incubated at 30°C and 135 rpm for 5 d. Biomass was then collected, washed once with distilled water, frozen overnight at −80°C, and lyophilized for 2 d. Chitin and chitosan were quantified by the MBTH method (20) following a previously described protocol (21), with values normalized to approximately 1 mg of dry biomass against a standard curve prepared with N-acetylglucosamine, and chitin calculated as the difference between the total and chitosan measurements. Two independent biological replicates were assayed, each in technical duplicate. Technical duplicates were averaged within each biological replicate, and each mutant was compared with WT by one-way ANOVA with Dunnett’s test on the replicate means. Chitin and chitosan measurements for each replicate are provided in **Dataset S4**.

**Melanization.** WT and the deletion mutants were pre-grown for 4 d on YNB with either glucose or D-lactate as carbon source, harvested, washed, and used for the melanization assay. Melanization was assessed by spotting serial dilutions of cells onto solid MM containing 1 mM L-DOPA, and pigmentation was monitored daily for 10 d at 30°C. Melanization was also tested on Bird Seed agar. For this assay, cells were grown overnight in 5 mL of YPD at 30°C (70 rpm), harvested by centrifugation, washed twice with 1× PBS (pH

7.0), and resuspended to an $OD_{600}$ of 2.0. Five sequential 10-fold serial dilutions were prepared from this suspension before spotting onto Bird Seed agar. Plates were incubated for 4 d at 30°C, 37°C and 37°C with 5% $CO_2$. Both assays were scored visually in three independent biological replicates.

**Macrophage interaction assays.** Murine macrophages of the J774A.1 cell line were maintained and harvested according to previously reported protocols (22, 23). For phagocytosis and survival assays, we followed the protocol described previously (24), with modifications. Briefly, strains were pre-grown for 4 d in MM with glucose, D-lactate, or pyruvate. Activated macrophages ($5 \times 10^5$) with 0.5 µg/mL lipopolysaccharide (LPS) and 10 ng/mL Mouse IFN-γ and *C. neoformans* yeast cells ($1.5 \times 10^6$, a 3:1 ratio of yeast to macrophage) were co-inoculated into a 12-well plate containing 0.5 mL of Dulbecco's Modified Eagle Medium (DMEM) and co-incubated for 2 h 37°C under 5% $CO_2$. The anti-glucuronoxylomannan monoclonal antibody 18B7 was used as an opsonin at a final concentration of 10 µg/mL. For phagocytosis analysis, images were acquired with a Zeiss Axiovert 25 Microscope at 100× magnification, and 40 infected macrophages (containing at least one yeast cell) were scored per strain and carbon source across the three biological replicates. For CFU determination, yeast cells were recovered after macrophage lysis with sterile distilled water for 45 min at 37°C and plated on Sabouraud dextrose agar and incubated for 48 h at 30°C. Survival was expressed as the percentage of yeast cells that grew after macrophage challenge, relative to parallel control wells without macrophages (one per strain, carbon source and biological replicate); the three control wells of each strain and carbon source were pooled before plating, so the replicates share a common control value. Three independent biological replicates were performed. Yeast counts per macrophage and survival values were averaged within each biological replicate, and each mutant was compared with WT within each carbon source by one-way ANOVA with Dunnett’s test. Whether the mutant phenotype depended on carbon source was tested by two-way ANOVA (strain × carbon source) with biological replicate as a blocking factor. Phagocytosis counts and CFU values for each replicate are provided in **Dataset S5**.

**Murine inhalation infection model.** Murine infection was performed as previously described (25). *C. neoformans* cells were prepared by culturing strains overnight in 5 mL YPD at 30°C and 70 rpm. Cells were collected by centrifugation, washed twice with sterile 1× PBS, counted with a hemocytometer, and adjusted to a final concentration of $4 \times 10^6$ cells/mL. Five- to six-week-old A/J mice were obtained from The Jackson Laboratory and used for the intranasal infection model. For each deletion mutant, eight mice were infected (four males and four females). The wild-type control group included seven mice, comprising three males and four females, because one male died during transport before infection and was not replaced. Mice were anesthetized with isoflurane and infected by intranasal instillation of 25 µL of inoculum, corresponding to $1 \times 10^5$ cells per mouse. Mice were monitored daily for disease signs for up to 23 d. Humane endpoint criteria included greater than 20% body weight loss, reduced grooming or mobility, labored breathing, social isolation, signs of disease progression, or any evidence of pain or distress. Animals were euthanized by

$CO_2$ exposure when they reached humane endpoints, according to guidelines established by the Duke University Animal Care and Use Program. Survival data were plotted as Kaplan–Meier curves, and each mutant was compared with WT by the log-rank (Mantel–Cox) test with Bonferroni correction for the two comparisons. Hazard ratios were estimated by the Mantel–Haenszel method. For fungal burden analysis, two additional mice per group, one male and one female, were used. Animals were euthanized at 21 d post-infection, by which time they were approaching humane endpoint criteria. Brains and lungs were dissected, weighed, and the left half of each organ was preserved in 10% neutral-buffered formalin for histological processing at the Duke Research Animal Pathology facility. The remainder of each organ was homogenized in sterile 1× PBS with steel beads and a bead beater. Organ homogenates were serially diluted 10-fold in 1× PBS to $10^{-4}$, and 100 µL of each dilution was plated on YPD agar supplemented with 50 µg/mL ampicillin and 30 µg/mL chloramphenicol. Plates were incubated at 30°C for 2 d, after which CFU were counted. Tissue fungal burden was calculated as CFU/g of tissue and $\log_{10}$-transformed. Each mutant was compared with WT separately for each organ by one-way ANOVA with Dunnett’s test on the transformed values. Survival data, fungal burden counts, and histopathology scores are provided in **Dataset S5**.

***Galleria mellonella* infection model.** *C. neoformans* strains were grown in YPD for 2 d and subsequently inoculated at an initial density of $1 \times 10^6$ cells/mL into 13-mL round-bottom tubes containing 4 mL of MM supplemented with glucose, D-lactate, or pyruvate as the carbon source. Cultures were incubated with agitation at 150 rpm at 30°C for 4 d. Yeast cells were then harvested, washed twice in 1× PBS (pH 7.0), and counted before injection. *Galleria mellonella* larvae were obtained from Vanderhorst Wholesale (Ohio, USA). Final-instar *G. mellonella* larvae weighing 175–225 mg were selected and divided into groups of 20. Each larva was injected into the left proleg with $1 \times 10^5$ cells suspended in 10 µL of 1× PBS, or 10 µL of 1× PBS alone as a mock-infection control. The mock group comprised the same 60 larvae for all three carbon-source comparisons and is shown as a shared reference rather than a condition-specific control. Following injection, larvae and pupae were maintained at 30°C and monitored daily for 12 d. Larvae were scored as dead when they failed to respond to mechanical stimulation with a sterile pipette tip. Larvae alive at day 12 were censored, as was one larva lost at day 10. Three independent experiments were performed, with 20 larvae per experimental group in each experiment ($n$ = 60 larvae per group). Survival was analyzed by Kaplan–Meier estimation, and each *dld1*Δ mutant was compared with WT within each carbon source by the log-rank (Mantel–Cox) test, with Bonferroni correction for the two mutant comparisons made within that carbon source. Hazard ratios were estimated by the Mantel–Haenszel method, and the analysis was repeated with stratification by biological replicate to confirm that the result did not depend on pooling larvae from the three experiments. Survival data for all larvae are provided in **Dataset S5**.

### Figures

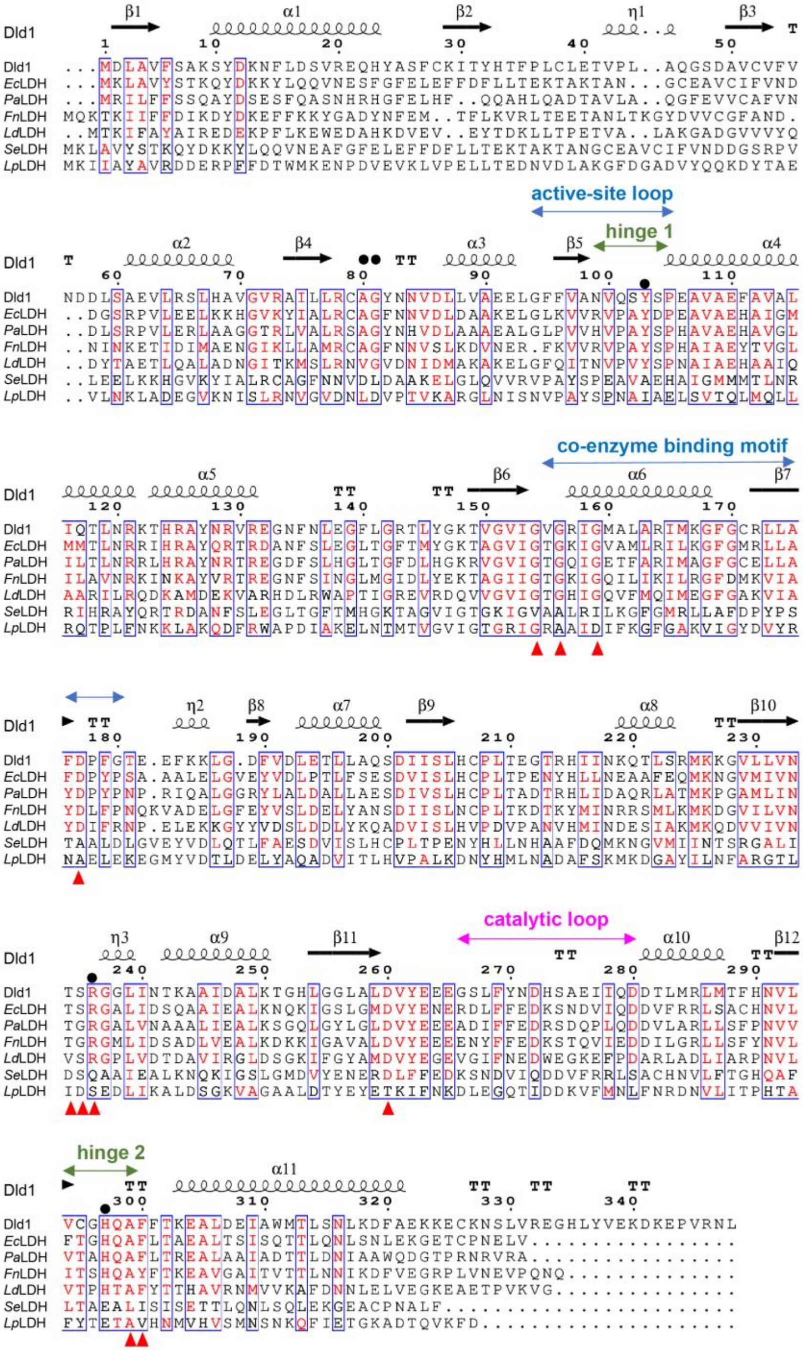


**Fig. S1. Protein sequence alignment of *C. neoformans* Dld1 and bacterial D-lactate dehydrogenases.** *Escherichia coli* K12 (*Ec*LDH; UniProt: P52643; PDB: 5Z1Z) (8), *Pseudomonas aeruginosa* PAO1 (PaLDH; UniProt: Q9I530; PDB: 6ABJ) (26), *Fusobacterium nucleatum* (*Fn*LDH; UniProt: Q8RG11; PDB: 5Z21)(8), *Lactobacillus delbrueckii* subsp. *bulgaricus* (*Ld*LDH; UniProt: P26297; PDB: 1J4A)(27), *Salmonella typhi* (*Se*LDH; UniProt: Q8Z780; PDB: 4CUJ); *Lactiplantibacillus plantarum* (*Lp*LDH; UniProt: Q88VJ2). The sequences were aligned using ClustalW (28) and presented using ESPript 3.0 (29). The annotation of secondary structure elements is based on Dld1 structure determined in this study. The conserved regions (active site loop, co-enzyme binding motif, hinge 1, hinge 2) and catalytic loop are highlighted with blue, green and magenta bars, respectively. NADH-contacting residues are highlighted with red triangles. Oxamate-interacting residues are marked with black circles.

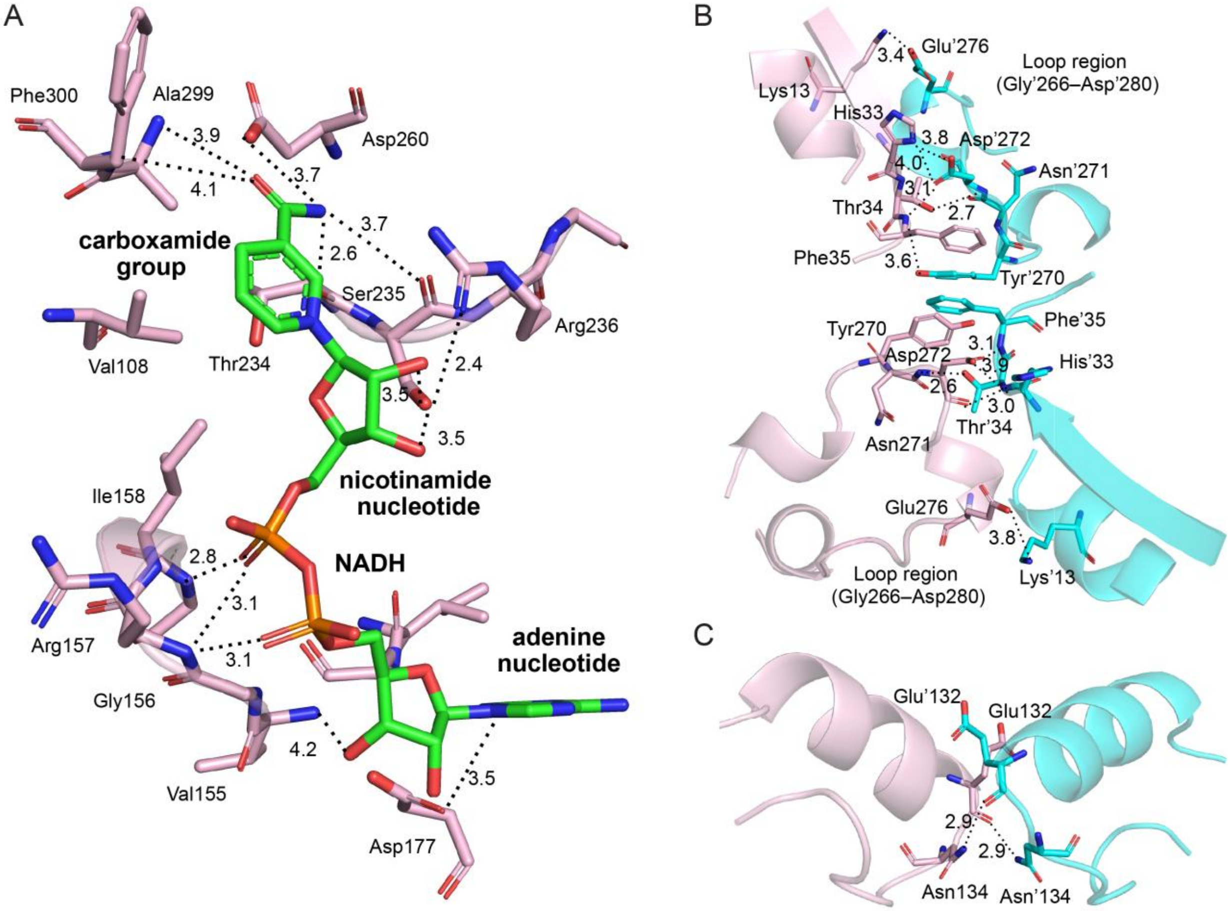


**Fig. S2. NADH binding in the dimeric assembly of Dld1. (A)** The NADH-binding pocket in Dld1. The major interactions in coordination of NADH binding are labeled and distances are presented. **(B** and **C)** The major (B) and minor (C) interacting interfaces between two subunits of Dld1:NADH dimer shown in panel A. The residues involved in the contacts are labeled, and distances (Å) are indicated by dashed lines.

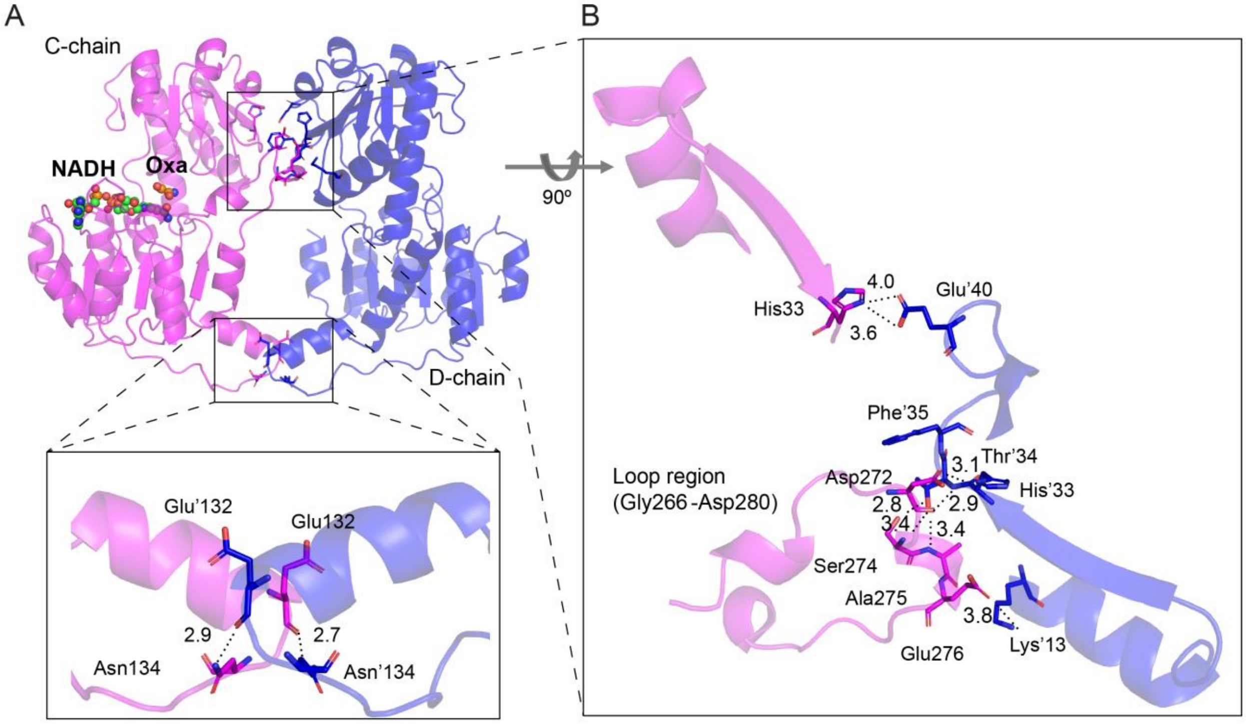


**Fig. S3. A distinctive dimeric interface in the tetrameric assembly of the Dld1 ternary complex. (A)** The interacting interfaces between subunits C and D of Dld1 ternary complex are boxed. Residues forming the minor interface (Glu132 and Asn134 from the respective subunits) are shown in stick presentation; the major interface is shown in **(B)**. The loop region (Gly266–Asp280) of Chain D is unmodeled, owing to the absence of corresponding electron density.

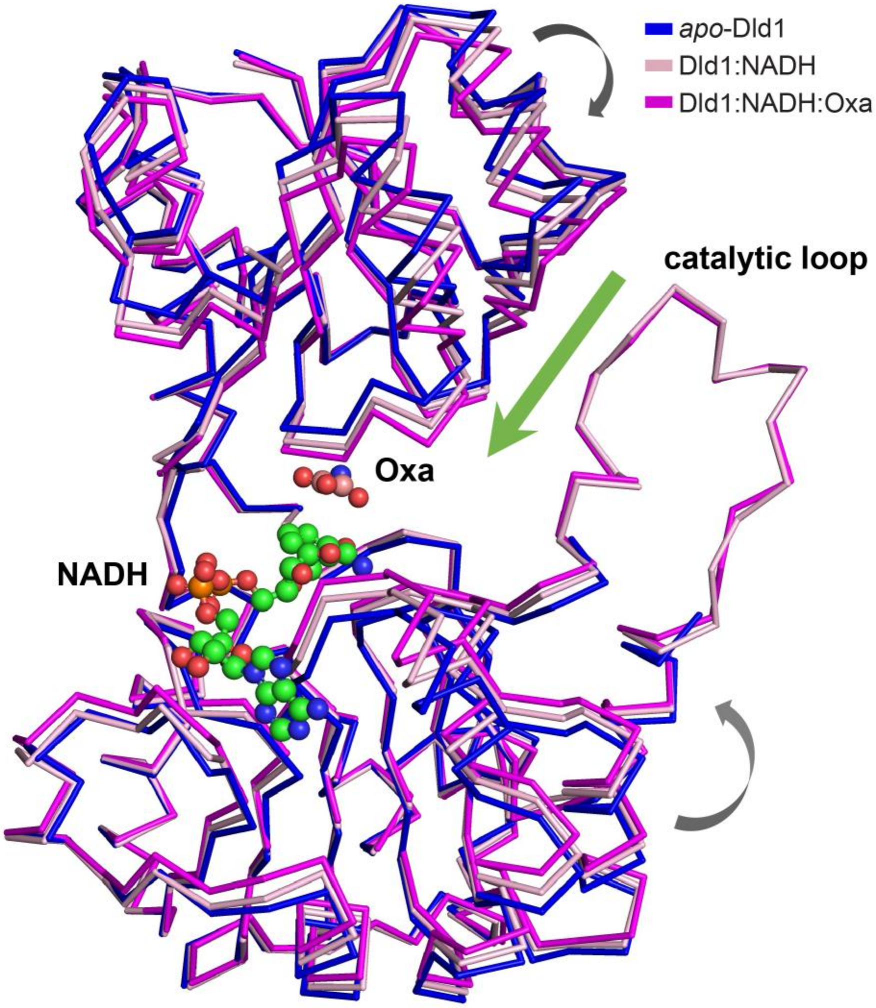


**Fig. S4. Conformational changes over different catalytic states of Dld1.** Superimposition of *apo*-Dld1 (blue), Dld1:NADH (pink), and Dld1:NADH:Oxamate (magenta) structures reveals subtle changes in global conformation of Dld1 between states. Both the catalytic and NAD-binding domains sequentially move inward upon binding of NADH and Oxamate. The green arrow indicates a putative substrate entry path between the catalytic loop and the catalytic domain.

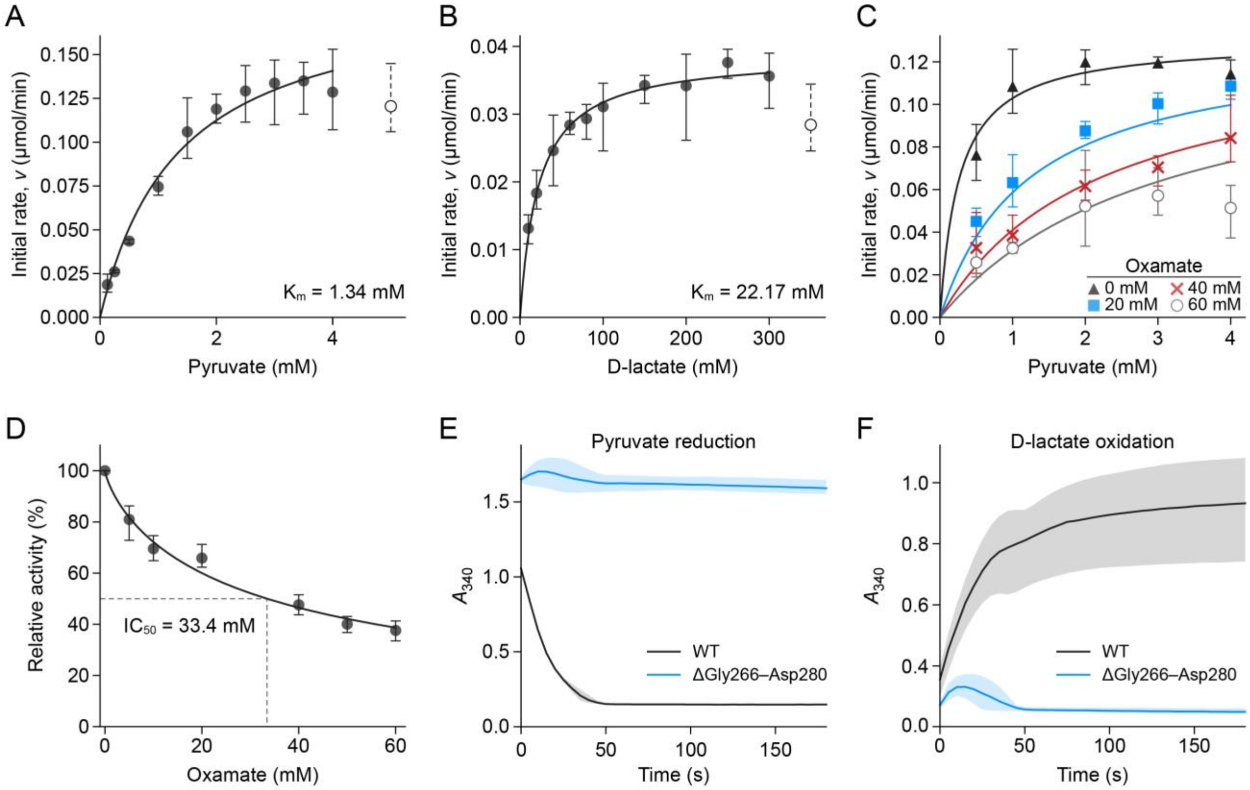


**Fig. S5. Enzymatic characterization of Dld1**. **(A** and **B)** Michaelis–Menten kinetics of (A) pyruvate reduction and (B) D-lactate oxidation by Dld1. Lines show the Michaelis–Menten fit to the mean rates; open symbols (5 mM pyruvate, 350 mM D-lactate) were excluded from the fits. **(C)** Inhibition of Dld1-catalyzed pyruvate reduction by oxamate at the concentrations indicated. Lines show a competitive-inhibition model fitted to all four series together. **(D)** Determination of the oxamate $IC_{50}$ for Dld1 at 2.5 mM pyruvate. Activity is relative to the reaction without oxamate, and the dashed line marks 50% activity. **(E and F)** The catalytic loop-deletion mutant (ΔGly266–Asp280) showed markedly reduced activity in pyruvate reduction (E) and D-lactate oxidation (F) relative to WT. Lines show the mean $A_{340}$ and shading the range. Initial rates in A–D were calculated over the first 30 s and are given in µmol/min for 0.5 µg of enzyme per 200 µL reaction; kinetic parameters are listed in Tables S2 and S3. Points show the mean of three independent experiments and error bars the range (minimum and maximum). Source data are provided in **Dataset S3** and, together with the analysis scripts, on Zenodo (DOI: [10.5281/zenodo.24662917](https://doi.org/10.5281/zenodo.24662917)).

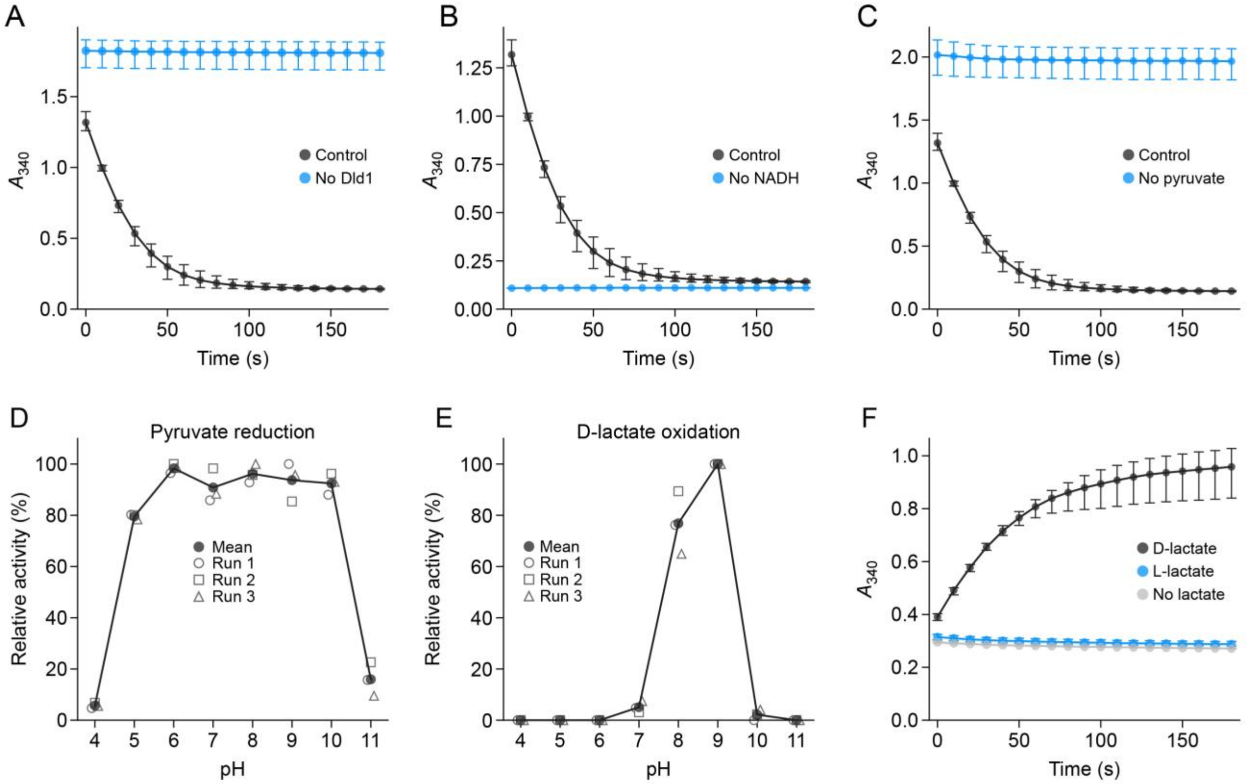


**Fig. S6. Control experiments for the Dld1 kinetic analyses.** **(A–C)** Pyruvate reduction, followed as the decrease in absorbance at 340 nm ($A_{340}$) as NADH is oxidized, with one component omitted from each reaction to confirm that all are required: (A) no Dld1, (B) no NADH and (C) no pyruvate. Control is the complete reaction. **(D and E)** pH dependence of pyruvate reduction (D) and D-lactate oxidation (E), expressed relative to the most active condition in each run. Rates were calculated over the first 60 s (D) or 300 s (E), and negative D-lactate rates were set to zero. Open symbols are the three independent experiments, filled symbols their mean. **(F)** Substrate specificity, followed as the increase in $A_{340}$ as $NAD^+$ is reduced, with D-lactate, L-lactate or no lactate. In A–C and F, points show the mean of three independent experiments and error bars the range (minimum and maximum). Source data are provided in **Dataset S3** and, together with the analysis scripts, on Zenodo (DOI: [10.5281/zenodo.24662917](https://doi.org/10.5281/zenodo.24662917)).

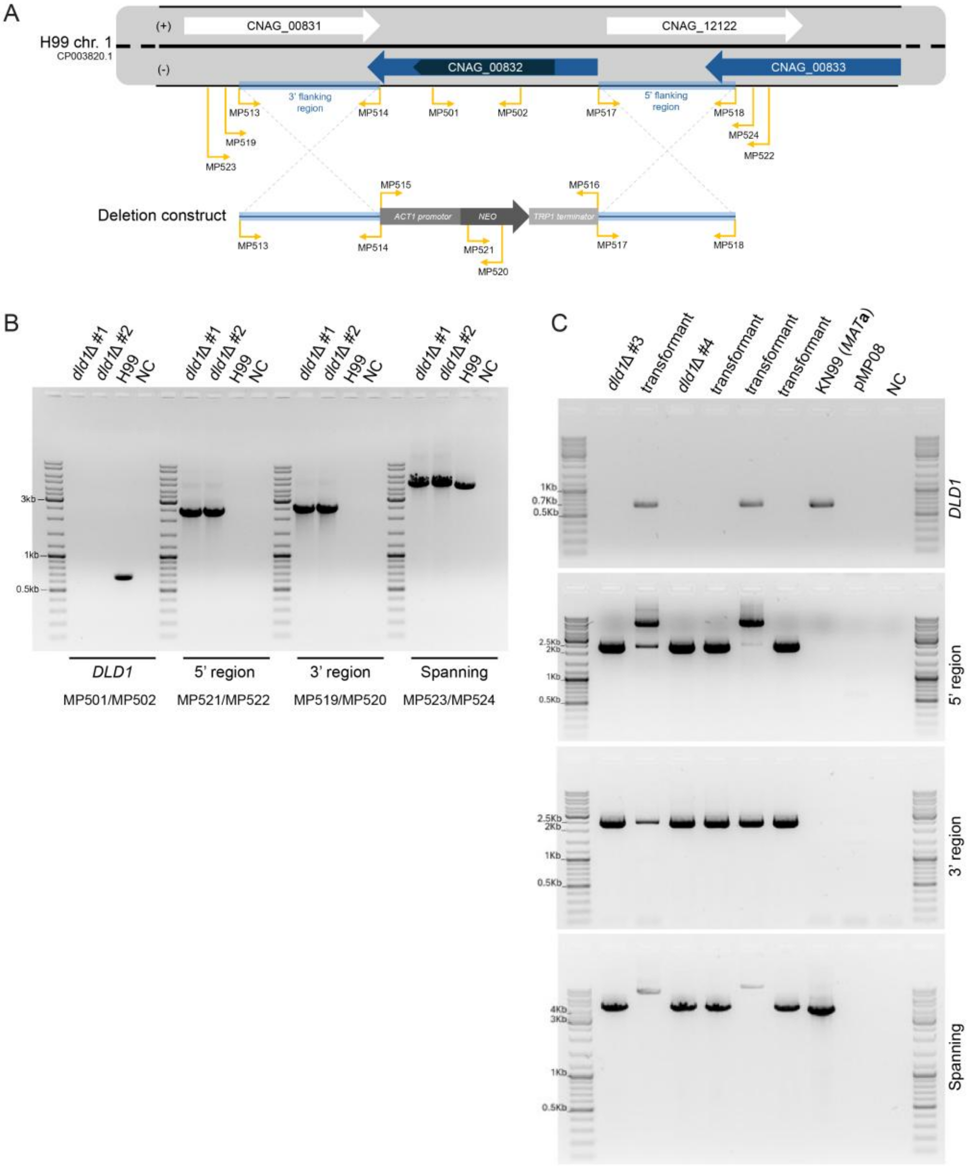


**Fig. S7. Construction and PCR validation of *dld1*Δ deletion mutants. (A)** Schematic representation of the *DLD1* locus on chromosome 1 of *C. neoformans* H99 and the deletion construct designed to replace the *DLD1* open reading frame (ORF) by homologous recombination. Neighboring annotated genes are shown as arrows indicating transcriptional orientation, with the plus and minus strands indicated. Yellow arrows indicate primer positions used for construct generation and PCR validation (MP501; MP502, MP513-MP524). The deletion construct contains the *NEO* resistance cassette, consisting of the *ACT1* promoter, *NEO* ORF, and *TRP1* terminator amplified from plasmid pJAF1(15), flanked by ~1 kb regions upstream and downstream homologous regions. Crossed lines indicate the corresponding homologous regions between the genomic locus and deletion construct. **(B)** PCR validation of two independent H99-derived *dld1*Δ::*NEO* deletion mutants (#1 and #2). Amplification of an internal *DLD1* fragment was used to confirm loss of the native gene, while PCR assays targeting the 5′ and 3′ integration junctions and spanning the entire locus confirmed replacement with the deletion cassette. H99 genomic DNA served as the parental-strain control, and a no-template reaction (NC) as the negative control. Primer pairs are indicated below the gels. **(C)** PCR validation of additional *dld1*Δ*::NEO* mutants (#3 and #4) generated in the KN99**a** (*MAT***a**) background, using the same internal DLD1, 5’ junction, 3’ junction, and locus-spanning assays. Additional transformants, parental KN99**a**, plasmid MP08, and a NC were as indicated above the lanes.

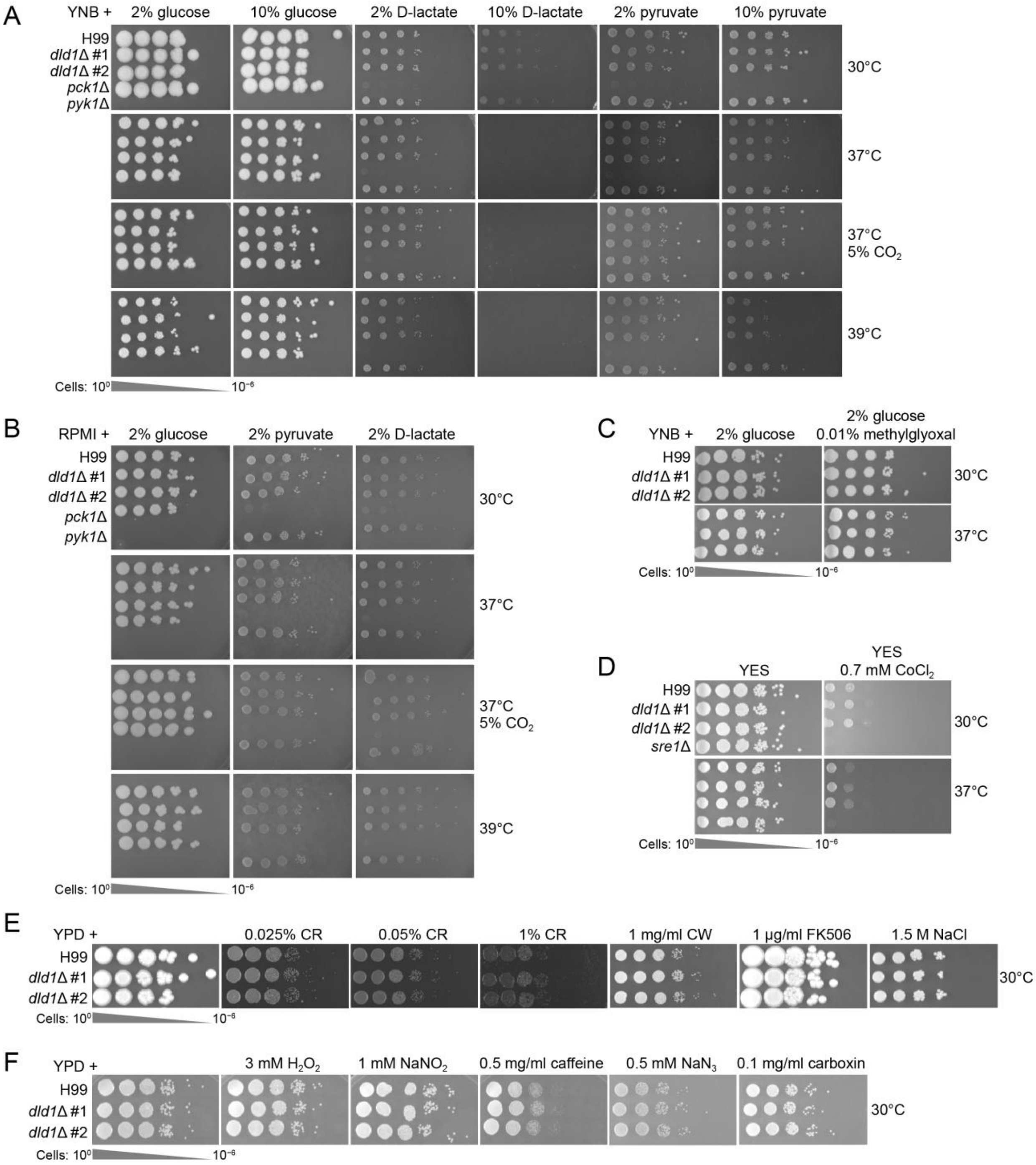


**Fig. S8**. See legend in next page.

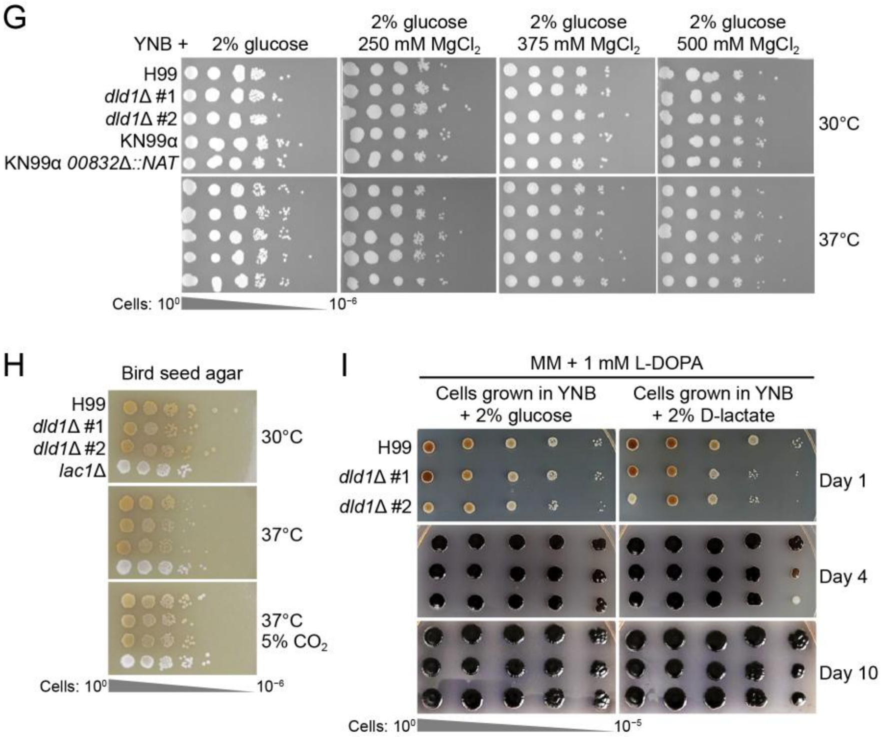


**Fig. S8. Broad phenotypic screening of *dld1Δ* mutants under carbon-source, stress, and melanization-inducing conditions.** Unless otherwise specified, assays included wild-type H99 and two independent *dld1Δ* mutants (#1 and #2). Tenfold serial dilutions ($10^0$–$10^{-5}$ or $10^{-6}$) were spotted as indicated. **(A)** Growth on YNB medium supplemented with 2% or 10% glucose, D-lactate, or pyruvate as the sole carbon source. Plates were incubated for one week at 30°C, 37°C, 37°C with 5% $CO_2$, or 39°C. The *pck1Δ* and *pyk1Δ* mutants were included as gluconeogenesis- and glycolysis-defective controls, with impaired growth on lactate and glucose, respectively (30). **(B)** Growth on RPMI medium supplemented with 2% glucose, pyruvate, or D-lactate. Plates were incubated for 3 d under the same temperature and $CO_2$ conditions as in panel A. **(C)** Growth under carbonyl stress on YNB containing 2% glucose, with or without 0.01% methylglyoxal, for 3 d at 30°C or 37°C. **(D)** Growth under chemically induced hypoxia stress on YES medium with or without 0.7 mM $CoCl_2$. The *sre1Δ* mutant was included as a hypoxia-sensitive control (31). Plates were incubated for 3 d at 30°C or 37°C. **(E)** Growth under cell wall stress (Congo red and calcofluor white), osmotic stress (NaCl), and calcineurin inhibition (FK506/tacrolimus) on YPD medium supplemented with the indicated concentrations of each compound. Plates were incubated for 3-4 d at 30°C. **(F)** Growth under oxidative ($H_2O_2$), nitrosative ($NaNO_2$), cell wall-associated (caffeine), and mitochondrial respiratory stress ($NaN_3$ and carboxin) on YPD medium supplemented with the indicated compounds. Plates were incubated for 2 d at 30°C. **(G)** Growth under magnesium stress on YNB containing 2% glucose and increasing $MgCl_2$ concentrations at 30°C or 37 °C. The KN99α *dld1Δ::NAT* mutant from the Madhani deletion collection (32) and its parental KN99α strain were included for comparison. **(H)** Melanin production on bird seed agar after 4 d at 30°C, 37°C, or 37°C with 5% $CO_2$. The melanin-deficient *lac1Δ* mutant was included as a negative control. **(I)** Melanin production following pre-growth on different carbon sources. Cells were pre-grown for 4 d in YNB containing either 2% glucose or D-lactate as the sole carbon source, then spotted onto MM supplemented with 1 mM L-DOPA. Plates were incubated at 30 °C and imaged on d 1, 4, and 10.

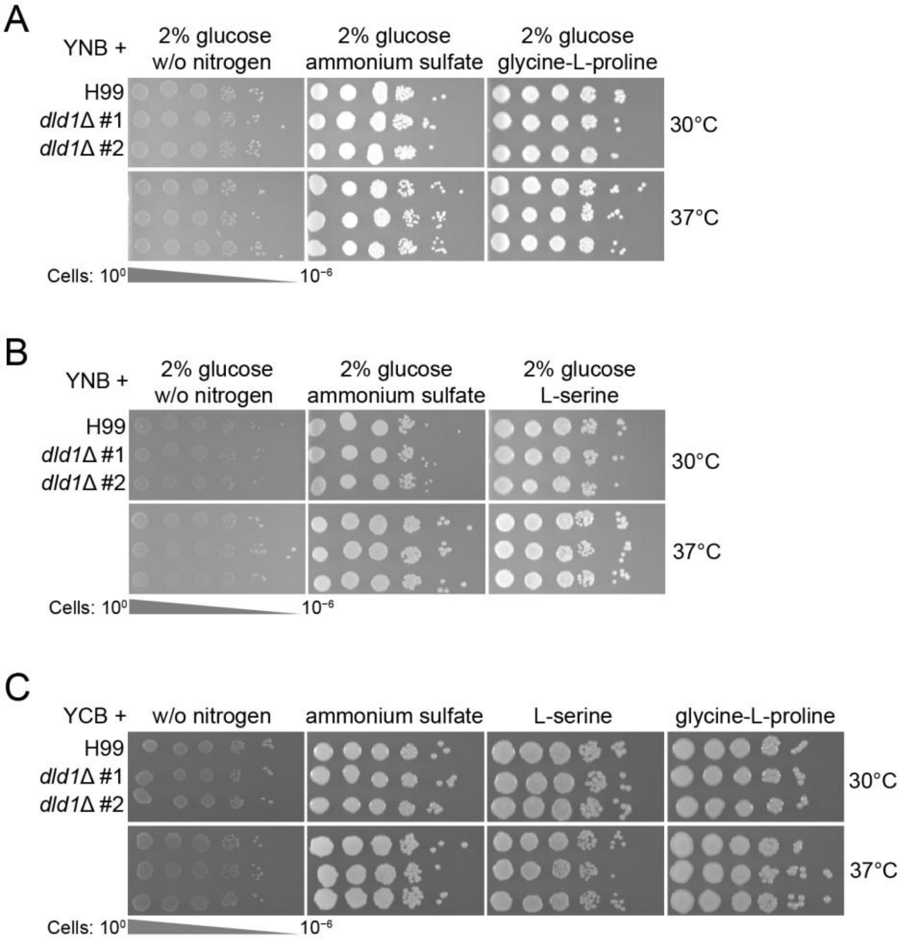


**Fig. S9. Follow-up testing of Biolog GEN III nitrogen-source phenotypes by spot assays.** Wild-type H99 and two independent *dld1*Δ deletion mutants were tested on YNB medium lacking amino acids and ammonium sulfate and supplemented with 2% glucose, or on yeast carbon base (YCB) medium lacking a nitrogen source. Nitrogen-free media served as negative controls, while ammonium sulfate, glycyl-L-proline, and L-serine were supplied at concentrations providing equivalent amounts of nitrogen. **(A)** Growth on YNB with ammonium sulfate or glycyl-L-proline as the nitrogen source. **(B)** Growth on YNB with ammonium sulfate or L-serine as the nitrogen source. **(C)** Growth on YCB with ammonium sulfate, glycyl-L-proline, or L-serine as the nitrogen source. Plates were incubated at 30°C or 37°C for 3 d. Tenfold serial cell dilutions ($10^{0}$–$10^{-6}$) were spotted as indicated. Tenfold serial dilutions ($10^{0}$–$10^{-6}$) were spotted as indicated. Biolog phenotypic profiles are provided in **Dataset S4**.

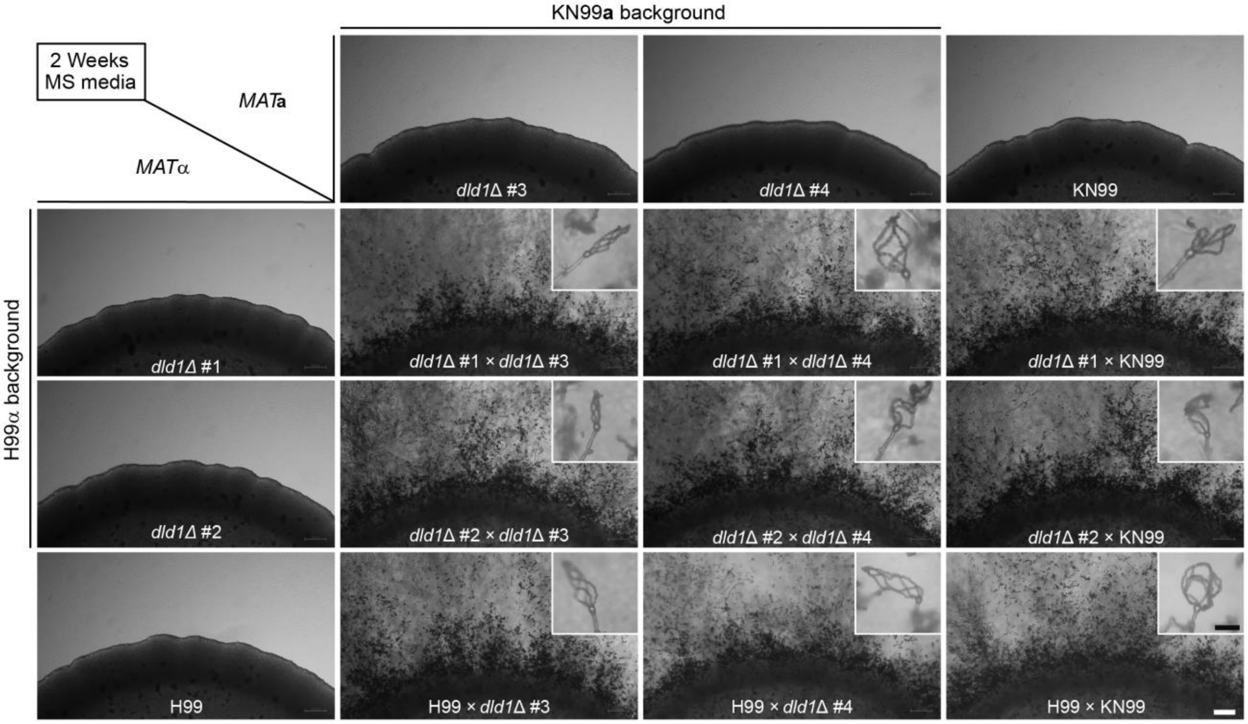


**Fig. S10. *DLD1* is dispensable for *C. neoformans* sexual reproduction.** Bilateral crosses were performed by mixing equal proportions of compatible *dld1*Δ mutants of opposite mating types (*MAT*α and *dld1*Δ *MAT***a**), while unilateral crosses paired each *dld1*Δ mutant with a wild-type strain of the opposite mating type. Mutants were generated in the H99 (*MAT*α) and KN99**a** (*MAT***a**) backgrounds. Solo cultures are shown in the top row and first column, and the remaining images show the indicated crosses. Insets show basidia with spore chains**.** Plates were incubated on MS medium for 2 weeks at approximately 23°C, in the dark, before imaging. White scale bar, 100 μm; black scale bar in insets, 10 μm.

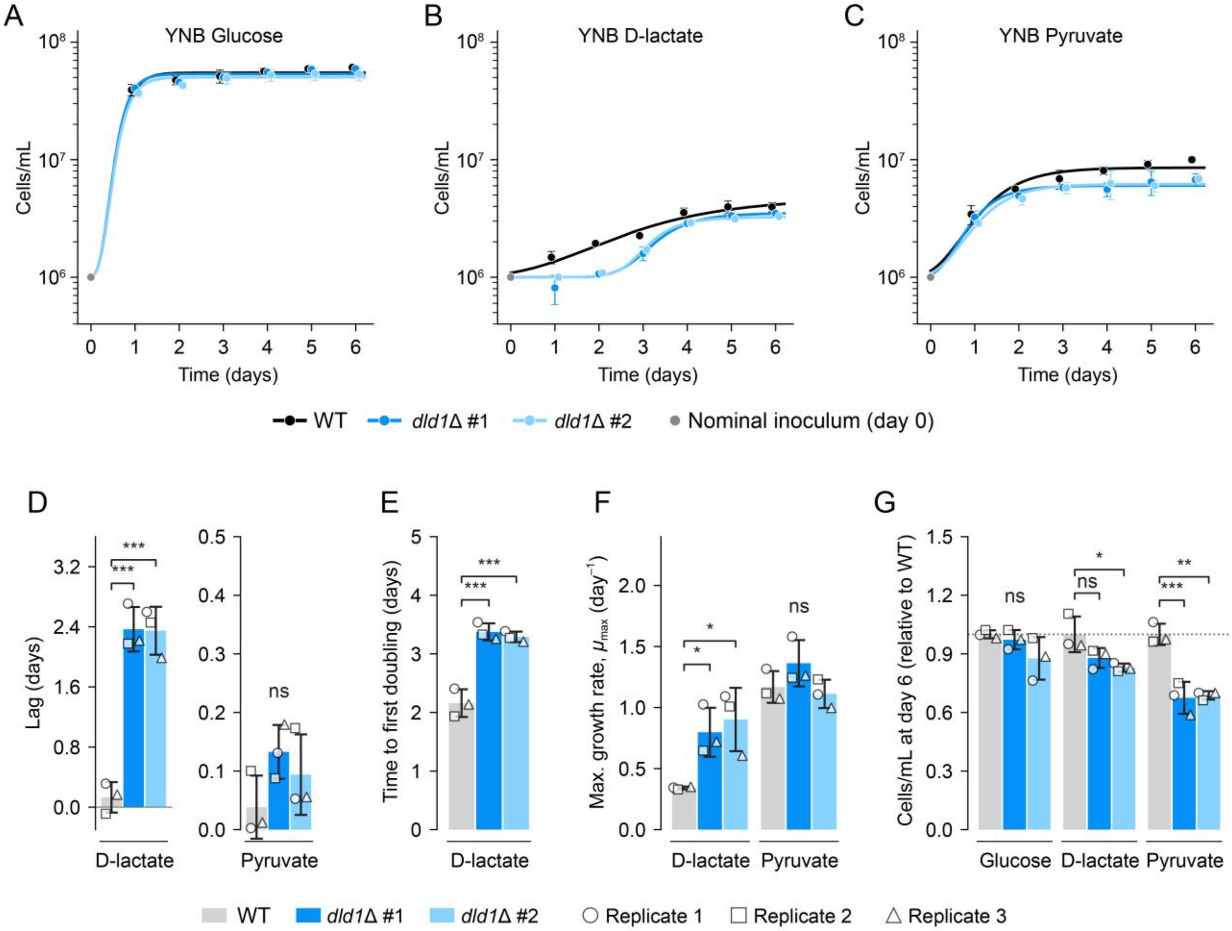


**Fig. S11. Growth-curve parameters of WT and *dld1*Δ mutants on glucose, D-lactate and pyruvate.** **(A–C)** Growth of WT and *dld1*Δ mutants in YNB with glucose (A), D-lactate (B) or pyruvate (C) as the sole carbon source, fitted with a modified Gompertz model. Points show the mean ± SD of three biological replicates (same data as Fig. 3A–C); lines show the mean of the fits to each replicate. The gray point at day 0 is the nominal inoculum ($1 \times 10^6$ cells/mL), used as the starting value for the fits. **(D)** Lag time from the Gompertz fits, shown at full scale for D-lactate and on an expanded scale for pyruvate; pyruvate lags are well below the 1-day sampling interval and indicate no detectable delay. **(E)** Time to the first doubling of the inoculum ($2 \times 10^6$ cells/mL), calculated by log-linear interpolation between measured time points, independent of the model and of day 0. It is shown for D-lactate only, because glucose and pyruvate cultures exceeded this density before day 1. **(F)** Maximum specific growth rate ($\mu_{max}$) from the Gompertz fits. On D-lactate, $\mu_{max}$ was 0.34 $day^{-1}$ for WT and 0.80–0.90 $day^{-1}$ for the mutants, corresponding to theoretical doubling times of about 49 h and 18–21 h respectively, at their maximum fitted growth rates **(G)** Cells/mL at day 6 relative to the WT mean for each carbon source (dotted line, WT = 1). Lag and $\mu_{max}$ are not shown for glucose (D, F), because all growth occurred between day 0 and day 1, so these parameters are not determined by the data. In D–G, bars show the mean ± SD of three biological replicates and open symbols the individual replicates (circle, square and triangle for replicates 1, 2 and 3). Within each carbon source, each mutant was compared with WT by one-way ANOVA with Dunnett’s test ($n = 3$): *$P < 0.05$, **$P < 0.01$, ***$P < 0.001$; ns, not significant. Fitted parameters for each replicate are available at Zenodo (DOI: [10.5281/zenodo.24662917](https://doi.org/10.5281/zenodo.24662917)).

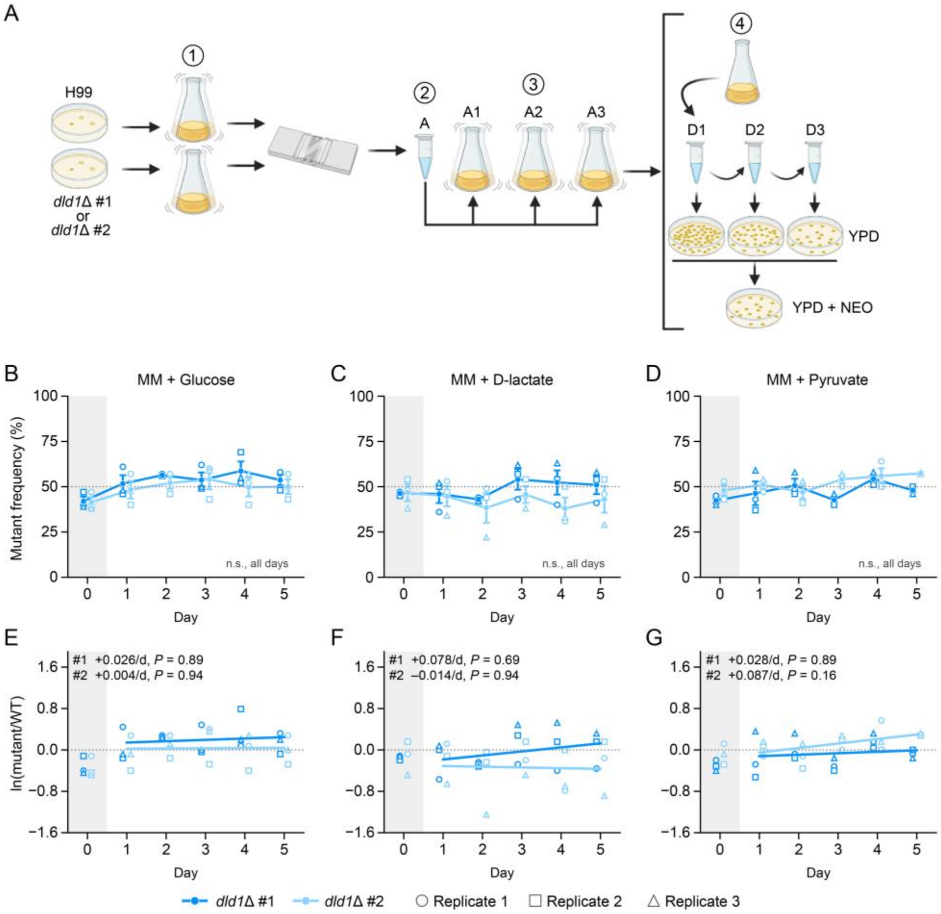


**Fig. S12. Loss of *DLD1* does not confer a competitive disadvantage on glucose, D-lactate, or pyruvate.** **(A)** Workflow used to compare the relative fitness of H99 and two independent *dld1*Δ mutants. Step 1: strains were precultured for 2 d in starvation medium. Step 2: cells were counted and H99 was mixed with either *dld1*Δ #1 or *dld1*Δ #2 at a 1:1 ratio. Step 3: triplicate competition cultures were inoculated at $2 \times 10^6$ cells/mL in MM supplemented with glucose, D-lactate, or pyruvate and incubated at 30°C for 5 d. Step 4: daily aliquots were serially diluted and plated on YPD, and 100 isolated colonies per replicate were transferred to YPD + NEO to determine the proportion of *dld1*Δ colonies. **(B–D)** Mutant frequency over time on glucose (B), D-lactate (C), and pyruvate (D). Open symbols, individual biological replicates; filled symbols, mean ± SEM of three replicates (points slightly offset for clarity); dotted line, parity. **(E–G)** ln(mutant/WT) for the same cultures with linear fits; slopes are given per day with $P$ values from linear regression, corrected by the Benjamini–Hochberg procedure across the six strain × carbon source comparisons. Day 0 (shaded) was sampled from each flask inoculated with the starved inoculum before any growth in competition medium and is shown as the starting reference but excluded from the fits in E–G and from the per-day comparisons in B–D, which test each day against day 1 by one-sample $t$ test with Benjamini–Hochberg correction across all 24 tests. No time point and no slope differed significantly from its reference (n.s.). Raw colony counts are provided in **Dataset S4**; fitted slopes are available at Zenodo (DOI: [10.5281/zenodo.24662917](https://doi.org/10.5281/zenodo.24662917)).

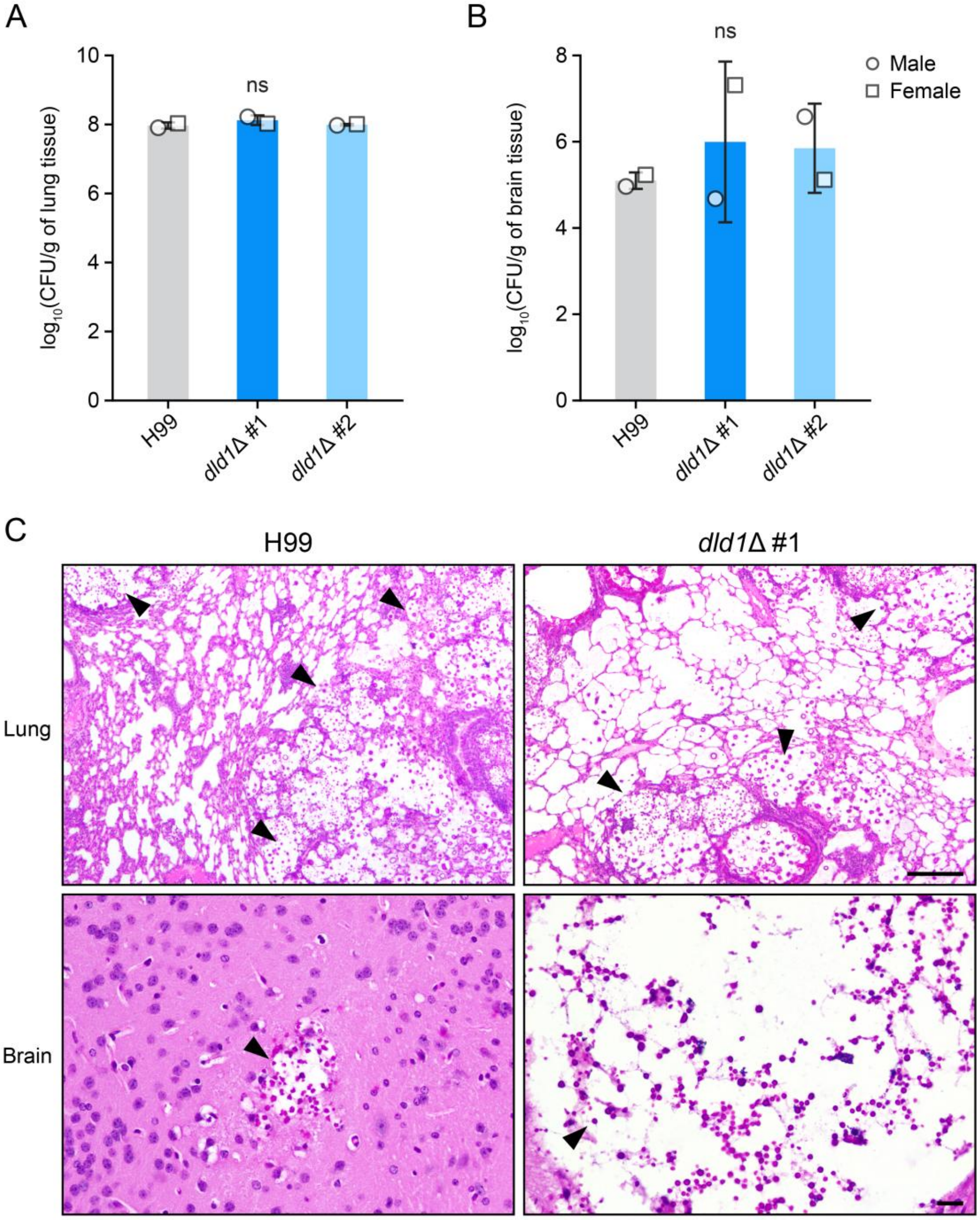


**Fig. S13. Loss of *DLD1* does not significantly alter tissue fungal burden in the mouse inhalation model. (A and B)** Fungal burden in the lungs (A) and brain (B) at 21 d post-infection, determined by CFU enumeration and plotted as $\log_{10}$(CFU/g of tissue). Two mice per strain were analyzed (one male and one female); symbols show individual animals and bars the mean ± SD of the $\log_{10}$ values. Each mutant was compared with H99 by one-way ANOVA followed by Dunnett’s multiple-comparison test on these $\log_{10}$ values (lung, $P = 0.33$ and 0.96; brain, $P = 0.72$ and 0.79; ns, $P \geq 0.05$). **(C)** Representative periodic acid–Schiff (PAS)-stained lung and brain sections from mice infected with H99 or *dld1*Δ #1; images from *dld1Δ* #1 are representative of the histological observations in both deletion mutants. Arrowheads indicate fungal cells. Scale bars: 200 µm (lung) and 20 µm (brain). Source data and per-animal histopathology scores are given in **Dataset S5**.

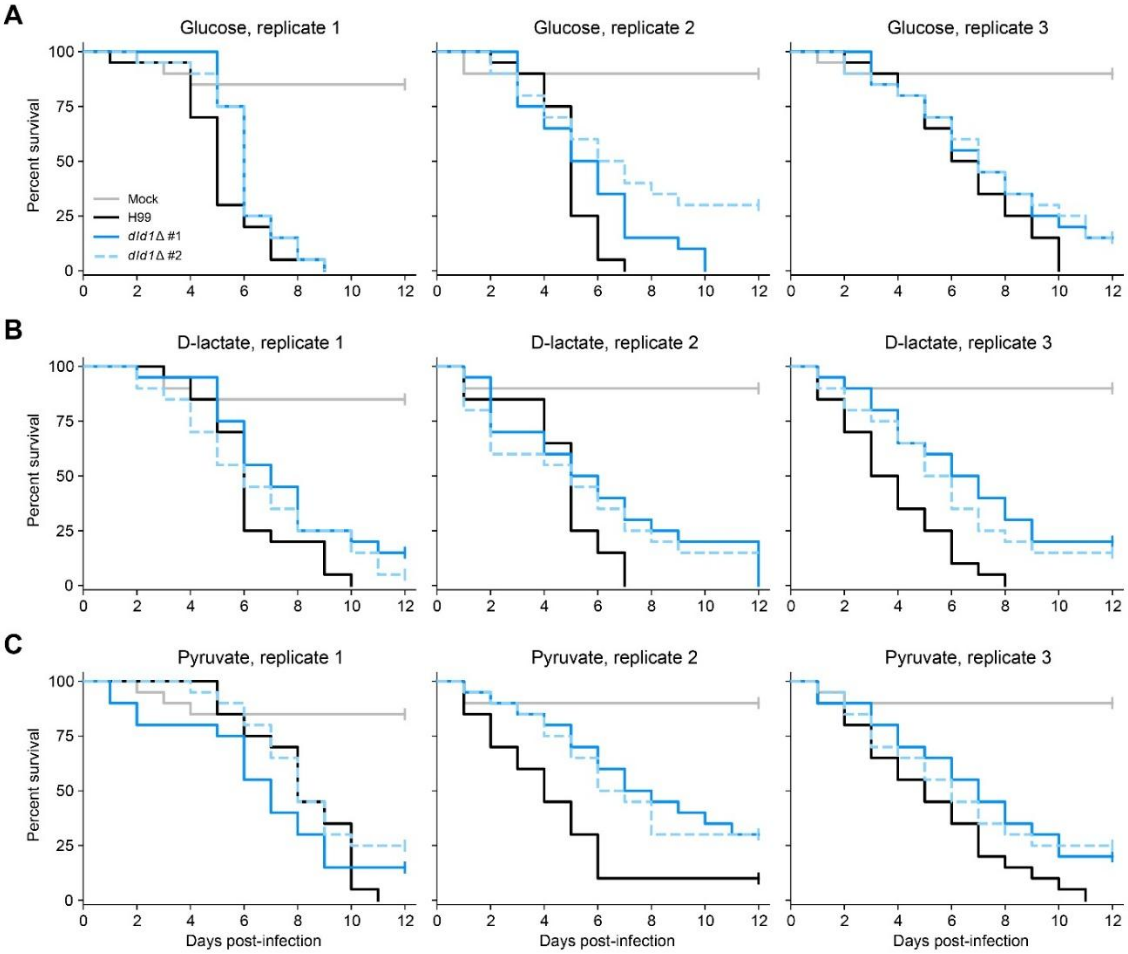


**Fig. S14. Survival of *Galleria mellonella* larvae in each biological replicate.** Kaplan–Meier survival curves for the three independent experiments pooled in Fig. 5B–D, with fungal cells pre-grown in MM with (A) glucose, (B) D-lactate, or (C) pyruvate. Each panel shows 20 larvae per group; tick marks indicate censored larvae. PBS-injected larvae (Mock) served as a control for the injection procedure, were shared across conditions, and were not included in statistical comparisons. Individual experiments of this size have limited power and were not tested separately; instead, a log-rank (Mantel–Cox) test stratified by replicate, comparing each *dld1*Δ mutant with H99, confirmed the pooled results for all six comparisons (Bonferroni-adjusted $P$ = 0.011 and 0.0019 for glucose, 0.00018 and 0.020 for D-lactate, and 0.044 and 0.0076 for pyruvate, for *dld1*Δ #1 and #2, respectively). Survival data for each replicate are provided in **Dataset S5**.

**Table S1.** Statistics of X-ray structure data collection, processing, structure refinement and validation of Dld1:NADH and Dld1:NADH:oxamate.

| | **DLD1:NADH** | **DLD1:NADH:Oxa** |
| --- | --- | --- |
| PDB code | 44OW | 45JE |
| **Data Collection** | | |
| Space group | C121 | $P12_11$ |
| Unit cell dimensions | | |
| $a, b, c$ (Å) | 79.912, 146.189, 73.283 | 86.953, 142.74, 125.372 |
| $\alpha, \beta, \gamma$ (°) | 90, 102.526, 90 | 90, 90.41, 90 |
| Resolution (Å)[a] | 27.57–2.101 (2.176–2.101) | 41.17–2.0 (2.071–2.000) |
| $R_{merge}$ | 0.0471 (0.6286) | 0.06218 (0.5333) |
| $I/\sigma I$ | 15.88 (1.93) | 13.08 (2.36) |
| Completeness (%) | 99.23 (97.57) | 99.14 (98.94) |
| Multiplicity | 3.4 (3.4) | 3.4 (3.5) |
| Total / Unique reflections | 163,613 (15,569) / 47,428 (4,633) | 695,348 (71,062) / 204,101 (20,353) |
| $CC_{1/2}$ | 0.999 (0.858) | 0.998 (0.766) |
| Search model (PDB) | AlphaFold model | 44OW |
| **Refinement** | | |
| $R_{work}/R_{free}$ | 0.1773/0.2090 | 0.1834/0.2124 |
| No. of atoms | | |
| Protein | 5,044 | 19,804 |
| Ligand | 100 | 348 |
| Water | 77 | 1,426 |
| B-factors ($Å^2$)[b] | | |
| Protein | 65.89 | 35.33 |
| Ligand | 61.97 | 39.82 |
| Water | 57.55 | 38.16 |
| RMS deviations | | |
| Bond lengths (Å) | 0.003 | 0.002 |
| Bond angles (°) | 0.569 | 0.493 |
| Ramachandran plot (%)[c] | | |
| Favored region | 96.17 | 96.05 |
| Allowed region | 3.71 | 3.87 |
| Disallowed region | 0.12 | 0.08 |

[a]Numbers in parentheses indicate the values in the highest-resolution shell.
[b]Average *B*-factor calculated using the average B script in PyMOL Molecular Graphics System (version 3.1.6.1).
[c]Ramachandran statistics generated with PHENIX.

**Table S2. Kinetic parameters of Dld1 compared with bacterial D-lactate dehydrogenases.**

| Enzyme | Organism | Reaction | $K_m$ (mM) | $V_{max}$ ($\mu mol \cdot min^{-1} \cdot mg^{-1}$) | Molecular mass (kDa) | $k_{cat}$ ($s^{-1}$) | $k_{cat}/K_m$ ($mM^{-1} \cdot s^{-1}$) | Source |
|---|---|---|---|---|---|---|---|---|
| Dld1 | *Cryptococcus neoformans* | Pyruvate reduction | 1.34 ± 0.25 | 376 ± 26 | 38.7 | 242.3 ± 16.9 | 180.8 ± 21.8 | This study |
| *Ec*LDH | *Escherichia coli* K-12 | Pyruvate reduction | 7.6 ± 0.1 | N.D. | 38.5 | 380 ± 5 | 50 ± 0.4 | PMID: 30149697 |
| *Fn*LDH | *Fusobacterium nucleatum* | Pyruvate reduction | 2.50 ± 0.06 | N.D. | 40.0 | 87 ± 1 | 35 ± 0.6 | PMID: 30149697 |
| *Pa*LDH | *Pseudomonas aeruginosa* PAO1 | Pyruvate reduction | 1.2 ± 0.1 | N.D. | 37.8 | 240 ± 6 | 200 ± 10 | PMID: 30149697 |
| *Lm*LDH | *Leuconostoc mesenteroides* | Pyruvate reduction | 2.66 | N.D. | 45.0 | 2,750 | 1,030 | PMID: 30008205 |
| Dld1 | *Cryptococcus neoformans* | D-lactate oxidation | 22.17 ± 1.81 | 77.5 ± 1.4 | 38.7 | 50.0 ± 0.9 | 2.26 ± 0.15 | This study |
| *Lm*LDH | *Leuconostoc mesenteroides* | D-lactate oxidation | 87.9 | 5,600 | 45.0 | 910 | 10.32 | PMID: 30008205 |

Values for Dld1 are fitted parameters ± standard error (SE) from a Michaelis–Menten fit to the mean rates of three independent experiments (see SI Materials and Methods).
1 U = 1 $\mu mol \cdot min^{-1}$, so $V_{max}$ values are expressed as $\mu mol \cdot min^{-1} \cdot mg^{-1}$.
N.D., not determined in the referenced study.

**Table S3. Inhibition of Dld1 by oxamate compared with bacterial D-lactate dehydrogenases.**

| Enzyme | Organism | Substrate | $K_m$ (mM) | $IC_{50}$ (mM) | $K_i$, oxamate (mM) | Source |
|---|---|---|---|---|---|---|
| Dld1 | *Cryptococcus neoformans* | Pyruvate | 1.34 ± 0.25 | 33.44 ± 2.06 | 5.54 ± 1.46 | This study |
| *Ec*LDH | *Escherichia coli* K-12 | Pyruvate | 7.6 ± 0.1 | N.D. | 80 ± 3 | PMID: 30149697 |
| *Fn*LDH | *Fusobacterium nucleatum* | Pyruvate | 2.50 ± 0.06 | N.D. | 51 ± 10 | PMID: 30149697 |
| *Pa*LDH | *Pseudomonas aeruginosa* PAO1 | Pyruvate | 1.2 ± 0.1 | N.D. | 2.0 ± 0.6 | PMID: 30149697 |

Values for Dld1 are fitted parameters ± SE from three independent experiments. $K_m$ values are those in Table S2. $IC_{50}$ was determined at 2.5 mM pyruvate, and $K_i$ by fitting a competitive inhibition model to all four oxamate series together (see SI Materials and Methods).
N.D., not determined in the referenced study.

**Dataset S1 (separate file)**. Bioinformatic analyses of *DLD1* and its co-expression network. (A) Genes co-expressed with CNAG_00832 retrieved from CryptoCEN. (B) Gene Ontology enrichment analysis of the co-expressed gene set. (C) Sequence-based subcellular localization predictions for Dld1 and related dehydrogenases from WoLF PSORT and DeepLoc 2.1, with the underlying scores.

**Dataset S2 (separate file)**. Strains, plasmids and primers used in this study. (A) Strains, with mating type, species, background, genotype and origin. (B) Plasmids, with relevant information, characteristics and references. (C) Primers, with sequences and purpose.

**Dataset S3 (separate file)**. Structural and biochemical characterization of Dld1. (A) Mass spectrometry peptide report for purified Dld1. (B) Protein identification mass spectrometry report. (C, D) wwPDB validation reports for the Dld1:NADH (PDB 44OW) and Dld1:NADH:oxamate (PDB 45JE) structures. (E) NADH standard curve. (F) Control reactions omitting enzyme, NADH or pyruvate, and substrate specificity with D- and L-lactate. (G, H) pH dependence of pyruvate reduction and D-lactate oxidation. (I) Activity of the catalytic loop-deletion mutant. (J, K) Michaelis–Menten data for pyruvate reduction and D-lactate oxidation. (L) $IC_{50}$ determination for oxamate. (M) Oxamate inhibition at varying pyruvate concentrations. Summary values derived from this dataset are given in Tables S1–S3.

**Dataset S4 (separate file)**. Phenotypic characterization of *dld1*Δ mutants. (A) Growth in defined carbon-source media, with cell counts per replicate. (B) Capsule volume measurements. (C) Biofilm formation. (D) Chitin and chitosan quantification. (E) Biolog phenotypic screen across 84 substrates. (F) Competition assay daily colony counts.

**Dataset S5 (separate file)**. Host interaction and virulence data. (A) Macrophage assays: yeast cells engulfed per infected macrophage and yeast survival after macrophage challenge. (B) *Galleria mellonella* survival. (C) Murine survival. (D) Fungal burden in lung and brain. (E) Histopathology scores.

#### SI References


1. R. Upadhya, C. Probst, J. A. Alspaugh, J. K. Lodge, Measuring stress phenotypes in *Cryptococcus neoformans*. *Methods Mol Biol* **2775**, 277–303 (2024).

2. M. A. Coelho, *et al.*, The complex evolution and genomic dynamics of mating-type loci in *Cryptococcus* and *Kwoniella*. *PLoS Biol* **23**, e3003417 (2025).

3. M. A. Coelho, *et al.*, Genomic and phenotypic insights into the expanding phylogenetic landscape of the *Cryptococcus* genus. *PLoS Genet* **21**, e1011945 (2025).

4. M. Kanehisa, M. Furumichi, Y. Sato, Y. Matsuura, M. Ishiguro-Watanabe, KEGG: biological systems database as a model of the real world. *Nucleic Acids Res* **53**, D672–D677 (2025).

5. M. T. Ødum, *et al.*, DeepLoc 2.1: multi-label membrane protein type prediction using protein language models. *Nucleic Acids Res* **52**, W215–W220 (2024).

6. P. Horton, *et al.*, WoLF PSORT: protein localization predictor. *Nucleic Acids Res* **35**, W585-587 (2007).

7. M. J. O’Meara, *et al.*, CryptoCEN: A co-expression network for *Cryptococcus neoformans* reveals novel proteins involved in DNA damage repair. *PLoS Genet* **20**, e1011158 (2024).

8. N. Furukawa, A. Miyanaga, M. Nakajima, H. Taguchi, Structural basis of sequential allosteric transitions in tetrameric d-lactate dehydrogenases from three gram-negative bacteria. *Biochemistry* **57**, 5388–5406 (2018).

9. W. Kabsch, Integration, scaling, space-group assignment and post-refinement. *Acta Crystallogr D Biol Crystallogr* **66**, 133–144 (2010).

10. M. D. Winn, *et al.*, Overview of the CCP4 suite and current developments. *Acta Crystallogr D Biol Crystallogr* **67**, 235–242 (2011).

11. P. D. Adams, *et al.*, The Phenix software for automated determination of macromolecular structures. *Methods* **55**, 94–106 (2011).

12. J. Jumper, *et al.*, Highly accurate protein structure prediction with AlphaFold. *Nature* **596**, 583–589 (2021).

13. P. Emsley, K. Cowtan, Coot: model-building tools for molecular graphics. *Acta Crystallogr D Biol Crystallogr* **60**, 2126–2132 (2004).

14. C. J. Williams, *et al.*, MolProbity: more and better reference data for improved all-atom structure validation. *Protein Sci* **27**, 293–315 (2018).

15. S. M. H. Chua, *et al.*, Structural features of *Cryptococcus neoformans* bifunctional GAR/AIR synthetase may present novel antifungal drug targets. *J Biol Chem* **297**, 101091 (2021).

16. M. D. Nelson, D. H. A. Fitch, Overlap extension PCR: an efficient method for transgene construction. *Methods Mol Biol* **772**, 459–470 (2011).

17. D. L. Toffaletti, T. H. Rude, S. A. Johnston, D. T. Durack, J. R. Perfect, Gene transfer in *Cryptococcus neoformans* by use of biolistic delivery of DNA. *J Bacteriol* **175**, 1405–1411 (1993).

18. J. Schindelin, *et al.*, Fiji: an open-source platform for biological-image analysis. *Nat Methods* **9**, 676–682 (2012).

19. S. Rodrigues Dos Santos Junior, *et al.*, *Cryptococcus neoformans* serotype A virulence and pathogenicity are capsular glucuronoxylomannan (GXM) motif composition dependent. *mBio* **16**, e0264625 (2025).

20. R. L. Smith, E. Gilkerson, Quantitation of glycosaminoglycan hexosamine using 3-methyl-2-benzothiazolone hydrazone hydrochloride. *Anal Biochem* **98**, 478–480 (1979).

21. E. Camacho, *et al.*, N-acetylglucosamine affects *Cryptococcus neoformans* cell-wall composition and melanin architecture. *Microbiology (Reading)* **163**, 1540–1556 (2017).

22. Q. Dragotakes, *et al.*, A conserved enzymatic toolkit targeting host cell metabolism is associated with *Cryptococcus neoformans* intracellular survival in protozoal and mammalian phagocytic cells. *PLoS Pathog* **21**, e1013787 (2025).

23. M. S. Fu, *et al.*, *Cryptococcus neoformans* urease affects the outcome of intracellular pathogenesis by modulating phagolysosomal pH. *PLoS Pathog* **14**, e1007144 (2018).

24. A. M. Nicola, A. Casadevall, In vitro measurement of phagocytosis and killing of *Cryptococcus neoformans* by macrophages. *Methods Mol Biol* **844**, 189–197 (2012).

25. P. P. Peterson, *et al.*, The *Cryptococcus neoformans* STRIPAK complex controls genome stability, sexual development, and virulence. *PLoS Pathog* **20**, e1012735 (2024).

26. M. Caplow, Location of the guanosine triphosphate (GTP) hydrolysis site in microtubules. *Ann N Y Acad Sci* **466**, 510–518 (1986).

27. A. Razeto, *et al.*, Domain closure, substrate specificity and catalysis of D-lactate dehydrogenase from *Lactobacillus bulgaricus* . *J Mol Biol* **318**, 109–119 (2002).

28. M. A. Larkin, *et al.*, Clustal W and Clustal X version 2.0. *Bioinformatics* **23**, 2947–2948 (2007).

29. X. Robert, P. Gouet, Deciphering key features in protein structures with the new ENDscript server. *Nucleic Acids Res* **42**, W320-324 (2014).

30. M. S. Price, *et al.*, *Cryptococcus neoformans* requires a functional glycolytic pathway for disease but not persistence in the host. *mBio* **2**, e00103-00111 (2011).

31. H. E. Brown, C. L. Telzrow, J. W. Saelens, L. Fernandes, J. A. Alspaugh, Sterol-response pathways mediate alkaline survival in diverse fungi. *mBio* **11** (2020).

32. C. D. Chun, H. D. Madhani, Applying genetics and molecular biology to the study of the human pathogen *Cryptococcus neoformans*. *Methods Enzymol* **470**, 797–831 (2010).
